# A structured population model of antigen-activated expansion of viral integration clones in people living with HIV

**DOI:** 10.64898/2026.12.19.775526

**Authors:** Lucas Böttcher, Alan S. Perelson, Tom Chou

## Abstract

Latent HIV-infected CD4^+^ T cells form persistent viral reservoirs that thwart the development of a cure. Antiretroviral therapy (ART) can suppress the viral load in HIV-infected individuals to an undetectable level; however, if therapy stops, long-lived latently infected T cells may reactivate and trigger a viral rebound. High-throughput sequencing studies have shown that the latent reservoir is populated by collections of latently infected T cells belonging to different clones defined by different viral integration sites (VIS). We construct an age-structured population model to track T-cell populations with common VISs. Using this framework, we derive and compute the total infected cell populations, the viral load, and the ranked expected clone abundances that can be compared with those derived from measured samples. The model explicitly predicts how the clonal populations expand upon proliferation events that may be triggered by antigen-induced activation of latently HIV-infected T cells. Specifically, we explore how the sampled clonal patterns depend on the strength and duration of the many proliferative bursts of T cells that occur over the infection history of a latently infected individual.

## 1. Introduction

Acquired immunodeficiency syndrome (AIDS) is caused by infection of CD4^+^ T cells with the human immunodeficiency virus type 1 (HIV-1). Untreated HIV infections cause a gradual depletion of these T cells which are important for a functioning adaptive immune system. Treatment with combination antiretroviral therapy (ART) can prevent infection or production of infectious HIV-1 virions and, within weeks, reduce the viral load to below the detection threshold, allowing the adaptive immune system to recover [1–3]. However, if ART is stopped, the viral load almost always rebounds. The time to viral rebound can vary significantly and appears to depend on the length of time after infection that has elapsed before ART is started and the duration of ART prior to cessation [4–6]. The re-emergence of the virus is attributed to proviruses that persist in quiescent T cells that can produce replication-competent virus after reactivation. These quiescent cells, called latently infected cells, form the latent HIV *reservoir* [7, 8] and are viewed as the major impediment to curing HIV [9–11].

Subpopulations of T cells relevant to HIV infection, latency, and rebound include naive T cells that remain in a resting state until they are activated by a cognate antigen [9]. Some activated T cells undergo blast transformation and proliferate while others deactivate and function as memory cells that can persist for long periods to respond to the same antigen in the future [12, 13]. HIV preferentially infects activated T cells and integrates its genome into the host cell DNA [14]. Productively infected T cells die quickly, with a half-life of about one day [15–17].

The T-cell compartments and their interaction with HIV have been mathematically modeled, typically using ordinary- or delay-differential equations (ODEs or DDEs) [2, 18–21], and have contributed to a better understanding of within-host HIV persistence and replication [22]. Early models of within-host HIV dynamics [15, 16, 23, 24] were based on three or four compartments representing different types of T cells and a global viral reservoir. Such models were useful for predicting the efficacy of ART. Stochastic models for viral rebound from a small number of latently infected cells have also been explored [25, 26].

Latently infected cells proliferate homeostatically as well as in response to antigen encounter [27–29]. Modeling the large number of distinguishable CD4^+^ T cell types is complicated because experimentally defined cell types, such as “resting,” “activated,” “effector,” and “memory” overlap. Many existing mathematical models do not distinguish the numerous biologically identified types of T cells and typically lump them into, *e*.*g*., uninfected, productively infected and latently infected pools, treating the population within each group as dynamically identical [30–33].

High-throughput DNA sequencing technologies [34–36] have made it possible to identify specific HIV-genome integration sites (ISs) [37–39], thus providing a new handle for analyzing the evolution of subpopulations of infected cells defined by their HIV IS. Related viral IS (VIS) and barcoding techniques have also been effectively used to quantify cell differentiation in hematopoiesis [40–42] and clonal expansion in cancers [43, 44], except in these systems, a set of cells with VISs are implanted rather than naturally infected.

The progeny of any cell with a particular barcode or VIS will carry the same barcode or VIS (neglecting mutations or other genomic rearrangements), providing a way to identify cells derived from a common founder cell or stem cell lineage (a “clone”). Thus, VIS analysis allows one to track the number of cells in each clone, distinguished by their different barcodes or VISs. Tracking populations of individual clones provides a higher resolution view of past processes that generated the different clones. In the context of HIV rebound, VIS analysis could also be used to infer when an infection occurred and how much the founder clone has proliferated. For example, it has been shown that the antigen-driven proliferation of infected CD4^+^ T cells, a key mechanism of HIV-1 persistence, occurs regardless of IS [29].

Describing the evolution of a large number of clones requires high-dimensional mathematical models, both deterministic and stochastic [41, 42, 45, 46]. Here, we derive a structured population model of viral integration events and proliferative bursts of activated T cells. The key assumptions in our mathematical model are (i) that there is a sufficiently large number of integration sites such that each viral integration occurs at a different site, and (ii) that the VISs are “neutral.” Assumption (i) is analogous to the infinite sites approximation used in mutation models of evolution [47]. Assumption (ii) means that integration into all sites is equally likely and that infected cells of the same type, regardless of VIS, have identical death, transition, and proliferation rates. This framework can be extended to non-neutral integration sites by stratifying cells according to different classes of VISs, as discussed in the Summary and Conclusions.

Although there are data indicating that certain VISs lead to enhanced proliferation [38, 48], more recent work points to an enrichment of intact proviruses in transcriptionally quiescent regions [49–51]. This enrichment may arise because cells with proviruses in repressive chromatin preferentially survive [52], especially after ART. Nonetheless, our initial neutral model will assume that viral integration occurs uniformly across the host cell genome. Since we do not need to track the specific identity of the VIS and are concerned only with the activity of the infected T cell, preferential integration into transcriptionally quiescent or active regions can be modeled by simply classifying different types of integration sites according to their different rates of proliferation and apoptosis. Integration bias among these types of sites is completely described by the probabilities that an individual viral genome integrates into sites of each specific type. In the Summary and Conclusions, we outline this approach for distinguishing integration into different types of sites, background, oncogenic, or transcriptionally quiescent.

Complementing more detailed and computationally complex models [53], our approach provides semi-analytic results that predict clone size distributions given HIV infection and T-cell proliferation parameter values, yet retains key infection and cell proliferation mechanisms. The distributions predicted under the simple “baseline” conditions can be compared against measured T-cell clone population sizes in humans [37, 38].

## 2. Mathematical model

In this study, we seek to formulate a model that can capture the clonal populations that evolve according to slow population changes, changes in viral load (pre-ART vs. on-ART), and antigen-activated proliferative bursts. Our model is based on the compartments successfully used in existing models to describe the biphasic decay in viral load [2], as summarized in Appendix A.

We propose a deterministic structured population model that tracks the mean clonal abundances of three infected cell types that participate in known mechanistic processes and that are distinguished by their birth and death timescales. Figure 1 depicts the three different pools of cells that carry the different proliferation and death timescales that are needed to generate the feature of latent infection and long-term rebound.

**Figure 1:**
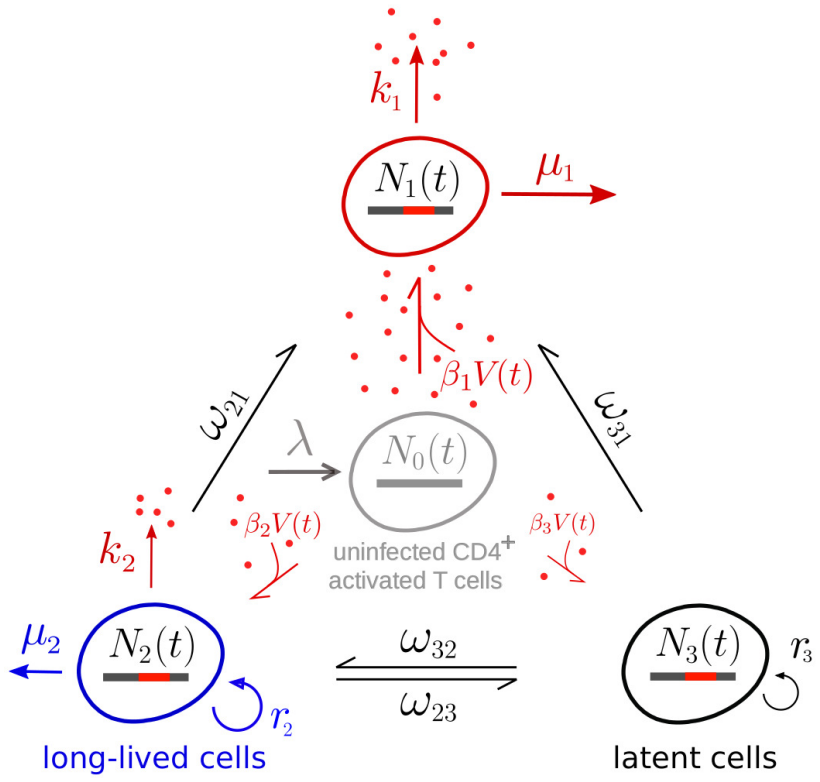
A schematic of the T-cell subpopulations used in our model. Uninfected T cells shown in the center (gray, concentration *N*_0_(*t*)) are produced at rate *λ*. After infection, but prior to ART, virus (at concentration *V* (*t*)) infects predominantly activated T cells, leading to a short-lived T-cell population (red, concentration *N*_1_(*t*)) that produces virus at rate *k*_1_ and contributes to the viral load. A small fraction of integration events occur in T cells transitioning into a less active state, leading to a long-lived infected T-cell population (blue, concentration *N*_2_(*t*)). These long-lived cells represent approximately 3 − 9% of all infected T cells, produce virus at rate *k*_2_, have a half-life of about 2 weeks, and possibly proliferate at rate *r*_2_. Most of these cells eventually die, but may also transition to active or latently infected cells, although explicit data on such transitions is lacking. The latently infected T cells (black, concentration *N*_3_(*t*)) have lifespans on the order of several months to a few years and thus have more opportunity to proliferate (at rate *r*_3_), forming a VIS lineage. After proliferating due to antigen activation latently infected cells could return to rest or become *N*_1_ or *N*_2_ cells. Despite longer lifespans and proliferation, latently infected T cells comprise a small fraction (< 1%) of the infected T-cell population. The total viral load and the four T-cell subpopulations; uninfected (gray), short-lived (red), long-lived (blue), and latent (black), are described by concentrations *V* (*t*), *N*_0_, and ***N***(*t*) = (*N*_1_(*t*), *N*_2_(*t*), *N*_3_(*t*)), respectively.

Our parsimonious model consists of a universal uninfected T-cell population, with concentration *N*_0_(*t*) at time *t*, and three infected cell types with concentrations denoted by ***N***(*t*) = (*N*_1_(*t*), *N*_2_(*t*), *N*_3_(*t*)). These populations include intact and defective provirus since both are included in sequencing and VIS analysis. The three infected T-cell phenotypes are (i) cells that rapidly produce virus and die quickly; (ii) long-lived infected T cells that produce virus; and (iii) latently infected T cells that do not produce virus but can proliferate, *e*.*g*., through antigen activation or homeostatic proliferation. A related model with these infected cell types has been investigated by Reeves et al. [54]. This kinetic structure predicts multiphasic decay of the viral load after the start of ART, as observed clinically [2, 55]. Measured viral load (including both infectious and noninfectious virions) dynamics provide an additional constraint on our model that will be incorporated in our results and analyses.

The dynamics of the uninfected T-cell concentration *N*_0_(*t*) can be described by the ODE

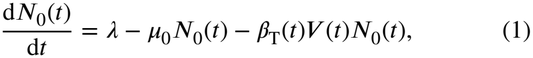

where *µ*_0_ is the average death rate of uninfected T cells, *λ* is the rate of thymic production of new T cells, and *β*_T_ is the effective second-order infection rate of uninfected T cells by all HIV particles, at concentration *V* (*t*). The parameter *β*_T_ describes an overall infection rate of the virus population, including infectious and defective virus particles. Dynamics of the viral load *V* (*t*) depend on the production rate of virus by short-lived and long-lived infected cells. Before HIV infection, *V* (*t*) = 0 and, assuming constant parameters, the steady-state uninfected cell population is 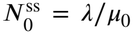, which provides an initial condition for *N*_0_(0) just prior to infection. The dynamics of the populations *N*_1_(*t*), *N*_2_(*t*), and *N*_3_(*t*) are modeled following established work [2]. The model, summarized in Appendix A, is used to match measured viral loads, constraining parameters in our overall framework.

The canonical mass-action ODE model (1) is augmented with

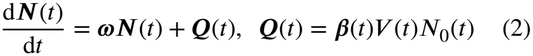

and

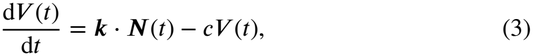

where ***β*** = (*β*_1_, *β*_2_, *β*_3_) is the vector of infection rates that generate each infected cell type (with *β*_T_ = *β*_1_ +*β*_2_ since *β*_3_ ≈ 0), ***k*** = (*k*_1_, *k*_2_, *k*_3_) is the vector of virus production rates of the different cell types, and ***ω*** represents the transition matrix

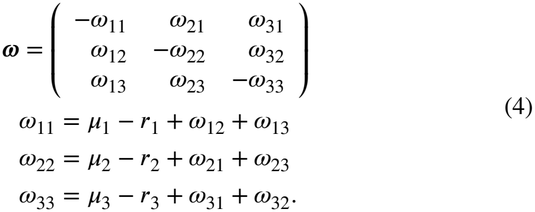

The diagonal terms of ***ω*** represent the effective growth rates (*i*.*e*., the differences between birth and death rates) minus all transition rates out of each cell type. The off-diagonal terms *ω*_*ij*_ (*i* ≠ *j*) represent transition rates from cells of type *i* into cells of type *j* and appear in row *j* and column *i* of ***ω***. In our HIV application, all cell-type transitions *ω*_*ij*_ ≈ 0 [7] except for *ω*_21_, *ω*_31_, *ω*_23_, and *ω*_32_. The proliferation rate of the *N*_1_ population is negligible compared to its death rate *µ*_1_, while long-lived infected T cells may proliferate within their approximately 2-week lifespan [2, 55]. From experimentally inferred values of population decays, we can estimate ranges of values for *ω*_11_ ≈ *µ*_1_, *ω*_22_ = *µ*_2_ − *r*_2_ + *ω*_21_ + *ω*_23_, and *ω*_33_ = *µ*_3_ − *r*_3_ + *ω*_31_ + *ω*_32_. Estimates of parameter values are listed in Table 1.

**Table 1.** Parameters for a three-compartment infected cell model that we used in our simulations. After the start of ART, we replace *β*_*i*_ by (1 − *ϵ*)*β*_*i*_. Since the measured viral load does not distinguish competent virus particles from defective ones, *V* (*t*) includes all HIV RNA. Therefore in the mass action model, the infectivity *β*_*i*_ includes the fraction of *V* (*t*) that is infectious, representing the effective infection (integration) rate of the total (infectious and defective) viral load. Similarly, if the populations *N*_1_ and *N*_2_ include both productive and nonproductive provirus, *k*_1_, *k*_2_ are effective virus production rates by their corresponding total infected cell populations. From [18], *N*_2_/*N*_1_ ≈ 0.05. Then, given the typical rate of T-cell production *λ* and assuming infection does not dramatically deplete *N*_0_, we find *N*_2_/*N*_1_ ≈ *ω*_12_/(*µ*_2_ + *ω*_21_), which is independent of *λ* and *µ*_1_. The total population is *N*_1_ ≈ (*µ*_2_ + *ω*_21_)*λ*/(*µ*_1_*µ*_2_ + *ω*_12_*µ*_2_ + *ω*_21_*µ*_1_). The parameter *λ* should be set so that about 1-2% of the T cells 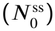 are produced per day.

| Parameter | Symbol | Value | Units | Source |
|---|---|---|---|---|
| T-cell prod. rate | *λ* | 1.6 × 10<sup>4</sup> | /mL/day | [39, 71–73] |
| uninfected T cell death rate | *μ*<sub>0</sub> | 0.016 | /day | [71] |
| infect. to *N*<sub>1</sub> | *β*<sub>1</sub> | 4.25 × 10<sup>−8</sup> | mL/day | [64] |
| infect. to *N*<sub>2</sub> | *β*<sub>2</sub> | 1.6 × 10<sup>−10</sup> | mL/day | [30, 74] |
| productively infected cell net death rate | *μ*<sub>1</sub> − *r*<sub>1</sub> | 1 | /day | [17] |
| long-lived infected cell net death rate | *μ*<sub>2</sub> − *r*<sub>2</sub> | 0.032 | /day | [71] |
| latently infected cell net death rate | *μ*<sub>3</sub> − *r*<sub>3</sub> | 0.000375 | /day | [67, 75] |
| long-lived → productively infected cell rate | *ω*<sub>21</sub> | 0.01 | /day | inferred |
| long-lived → latent cell rate | *ω*<sub>23</sub> | 0.01 | /day | [39] |
| latent → productively infected cell rate | *ω*<sub>31</sub> | 0.0001 | /day | inferred |
| latent → long-lived infected cell rate | *ω*<sub>32</sub> | 0.00005 | /day | [39] |
| ART effectiveness | *ϵ* | 0.97 | – | [39, 73] |
| viral clearance rate | *c* | 23 | /day | [39, 73] |
| viral prod. rate/*N*<sub>1</sub> cell | *k*<sub>1</sub> | 750 | /day | [56, 58] |
| viral prod. rate/*N*<sub>2</sub> cell | *k*<sub>2</sub> | 275 | /day | inferred |
| initial viral load | *V*(0) | 50 | /mL |  |

Equations (1), (2), and (3) characterize a general three-cell-type mass-action model. Since we neglect transitions from *N*_1_ to both *N*_2_ and *N*_3_, the only role of productively infected cells in our model is to produce virus that accelerates the generation of infected long-lived cells (*N*_2_) and latently infected cells (*N*_3_). Latently infected cells can also arise through *N*_2_ → *N*_3_ transitions occurring at rate *ω*_23_.

These viral and T-cell population dynamics are initiated by the first virus integration event that generates an intact provirus. The model is initialized at *t* = 0 after infection with a small number of virions (*V* (0) > 0) and *N*_0_(0) = *λ*/*µ*_0_. ART reduces infectivity according to ***β*** → (1 −*ϵ*)***β***, where *ϵ* denotes treatment efficacy. The source of new infected cells, ***Q***(*t*) in Eq. (2), is correspondingly reduced to (1 − *ϵ*)***Q***(*t*). For high-efficacy ART with *ϵ* ≈ 0.97, one may neglect (1 − *ϵ*)***Q***(*t*) altogether, rendering Eq. (2) linear. In this case, on-ART dynamics of ***N***(*t*) no longer depend on *V* (*t*). As such, Eq. (3) is also linear, describing a decaying viral load *V* (*t*). Using initial conditions describing populations just before ART, Eqs. (2) and (3) include previously studied within-host HIV models that lead to multiphasic viral-load decay after ART administration [2, 55].

### 2.1. Parameter values, viral loads, and infected cell populations

To calibrate our model, we first estimate the parameters of the ODE system given in Eqs. (1), (2), and (3). The production rate of all virions (infectious and defective) by short-lived, infected cells *N*_1_ is *k*_1_ ≈ 10^3^ copies/day/cell (*k*_1_ can vary in the range 10^2^ − 5 × 10^4^ copies/day/cell [20, 56–58]). Since cells that produce large amounts of virus per unit time are expected to be killed rapidly by viral cytopathic effects or by immune cells, long-lived infected cells most likely produce virus at a much slower rate [59, 60]. Thus, the viral production rate of cells in the *N*_2_ population is assumed to be *k*_2_ ≪ *k*_1_. Latently infected cells, even when they participate in homeostatic proliferation, do not produce virus [61, 62] so we set *k*_3_ = 0. The intrinsic virus clearance rate is *c* ≈ 23/day [63].

Cells producing virus rapidly (*N*_1_ population) die quickly with *µ*_1_ ≈ 1/day [17] so their proliferation is rare. They are generated by infections at rate *β*_1_ ≈ 0.5 × 10^−7^mL/day [64], although other estimates deviate by an order of magnitude, *e*.*g*., Vaidya et al. [65]. What is unknown is whether *N*_1_ → *N*_2_, *N*_3_, and if so, what their transition rates *ω*_12_, *ω*_13_ are. However, these transitions are likely irrelevant because of the fast death rate of short-lived actively infected cells and can be neglected.

Latently infected cells (*N*_3_) are generally identified as resting central memory CD4^+^ T cells. The long-lived *N*_2_ pool produces virus at a reduced rate (we use *k*_2_ ≈ 275/day) and has a half-life of about 12 − 14 days [2, 55]. Latently infected T cells are transcriptionally inactive and have multi-month or multi-year lifetimes estimated to be ∼ 44 months [66, 67]. Using a typical transition (activation) rate *ω*_31_ ≈ 10^−4^/day [39] and the observation that viral loads rebound approximately 10 days [68] after cessation of ART, allows us to estimate the order of magnitude of the number of latently infected cells in a patient at the time of ART cessation. Since short-lived, productively infected cells die at rate *µ*_1_ ≈ 1/day, their population in an individual immediately before ART cessation should largely arise from activation of latently infected cells, *i*.*e*., *N*_1_ ≈ *ω*_31_*N*_3_/*µ*_1_.

Using such established estimates of parameter values, we first numerically solve Eqs. (1), (2), and (3) to find *V* (*t*) that matches the patient aggregated viral load data from Ref. [69]. Our choice for representative parameter values also produces typical uninfected CD4^+^ T-cell abundances that decrease to about half the normal level at about 6-7 weeks after infection. T cell and viral load dynamics *after* ART is initiated at time *T*_s_ are approximated by a linear model (when *V* (*t* > *T*_s_) ≈ 0) with dynamics that follow four exponential decay rates *µ*_1_, *c*, and

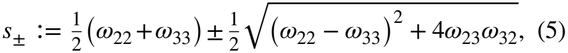

where *ω*_22_ ≡ *µ*_2_−*r*_2_+*ω*_21_+*ω*_23_ and *ω*_33_ ≡ *µ*_3_−*r*_3_+*ω*_31_+*ω*_32_. Here, −*s*_±_ are the eigenvalues of the lower-right 2 × 2 block of ***ω*** that couples the dynamics of long-lived and latently infected cells after ART. We have chosen parameters so that the corresponding decay rates *s*_±_ lead to (ln 2)/*s*_+_ ≈ 13 days and (ln 2)/*s*_−_ ≈ 44 months, consistent with known estimates of the decay times of long-lived and latently infected T cells. The representative parameter values used to generate Fig. 2 and all subsequent simulations are given in Table 1. All model parameters are also available in our code repository accompanying this submission [70].

**Figure 2:**
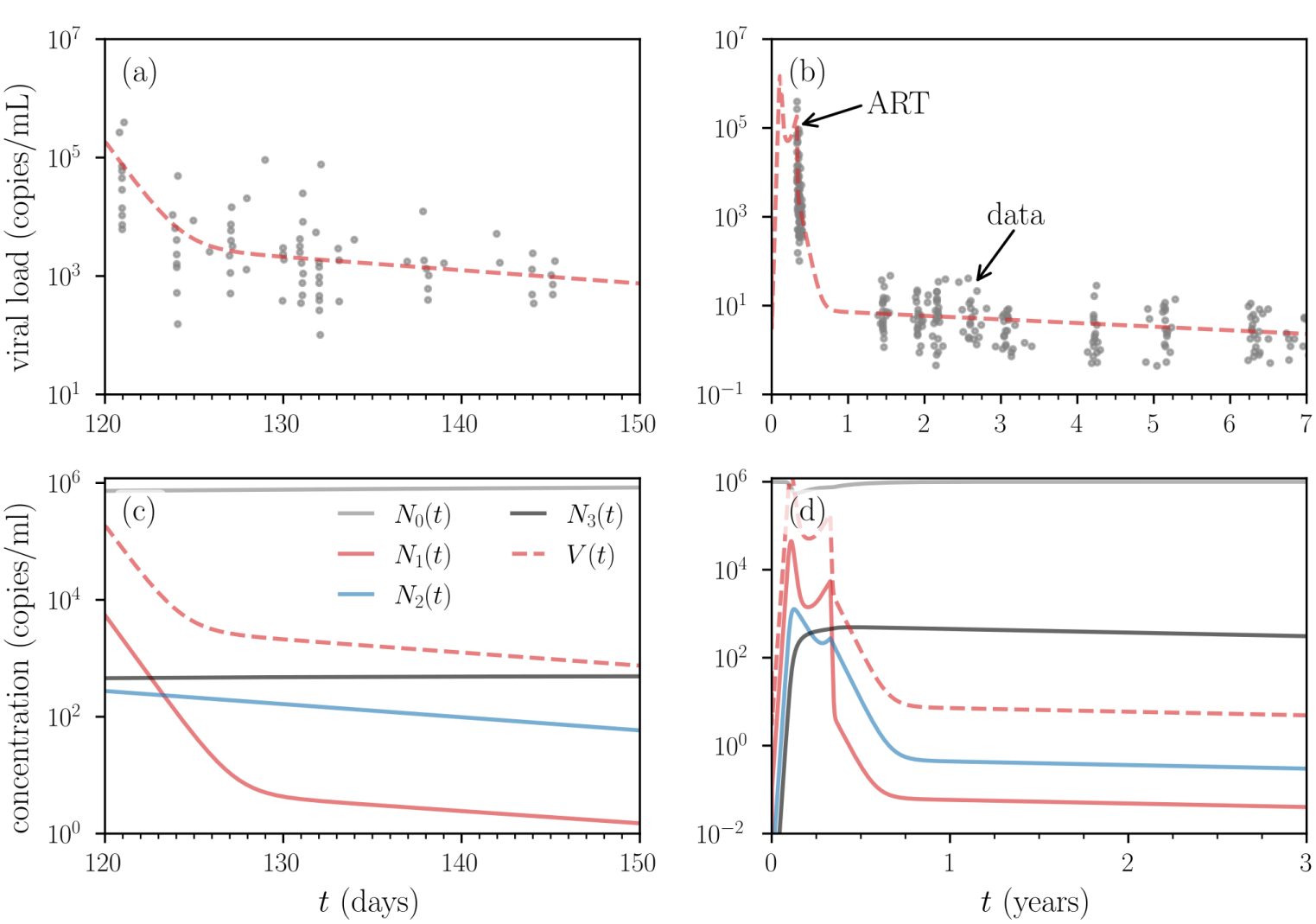
Numerically computed viral load *V* (*t*) and cell populations *N*_0_(*t*), ***N***(*t*) before and after ART. The parameters used are those given in Table 1, chosen to be consistent with existing literature estimates and to best match the aggregated viral load data. (a, b) Grey dots represent empirical data aggregated from multiple patients (longitudinal viral load trajectories are not provided) [69], plotted over short and long time scales. The initial rapid decay of the viral load after the initiation of ART [see panel (a)] is determined by the decay rate *s*_+_ and is followed by a slower decay determined by *s*_−_ shown in (b). (c, d) The corresponding populations *V* (*t*), *N*_0_(*t*), and ***N***(*t*) for short and long times. In these simulation results, ART is started at *T*_s_ = 120 days.

### 2.2. Lineage-structured population model

Once HIV integrates into an uninfected cell, the resulting infected cell can produce more virions. Although the length of the human genome is much greater than the viral genome (by a factor of approximately 10^5^), there are known preferred integration regions [76, 77] which can vary from tissue to tissue [78]. Thousands to tens of thousands of viral integration sites have been identified from sampling and sequencing [38, 79]. Because expanded clones contribute disproportionately to sampled cells, incomplete sampling can underestimate the total number (richness) of distinct integration sites.

To make our analysis tractable, we will assume that all integrations within a volume of T cells lead to a unique VIS, an approximation often used in gene mutation models [47]. Multiple cells carrying the same VIS are assumed to result only from cell proliferation. Finally, even though there is evidence that proliferation can depend on integration sites [38, 80], we first assume a neutral VIS model in which proliferation, death, and transition rates do not depend on the specific VIS.

To track each subpopulation of cells (clones) generated by each viral integration event occurring at different times, we generalize Eq. (2) to an age-structured PDE, but retain Eqs. (1) and (3). We assume that each viral integration at time *τ* generates a new VIS [81] which allows us to define a VIS clone uniquely by its “lineage age” *a* = *t* – *τ* ≥ 0, the time elapsed since the first cell of a specific VIS clone was infected. Thus, there is a one-to-one correspondence between the integration time *τ* of a founder cell (or lineage age *a*) and the VIS identity. For example, if descendant cells from the first integration event survive, they constitute the “oldest” VIS clone. Thus, clones are defined by their oldest-to-youngest lineage ordering. Alternatively, one can define each VIS clone by its time of birth *τ* (time of viral integration into the founder T cell). Thus, at any time *t* after the first integration, the infected cells are stratified by clone, labeled by their age *a* (or alternatively, by their times of birth *t* − *a*). The expected numbers of short-lived, long-lived, and latently infected T cells with clonal age in (*a, a* + d*a*) are defined by the densities ***n***(*a, t*) := (*n*_1_(*a, t*), *n*_2_(*a, t*), *n*_3_(*a, t*)). Note that ***n***(*a, t*) is a density in number (concentration) and in lineage age *a*. That is, ***n***(*a, t*)d*a* is the expected number of cells per volume that are part of a lineage with age in (*a, a* + d*a*). The concentrations ***N***(*t*) are related to ***n***(*a, t*) through

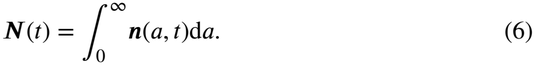

Following standard derivations of evolution equations for structured populations [82–85], we find

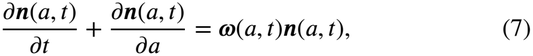

where ***ω***(*a, t*) is the age-dependent generalization of the transition rate matrix given in Eq. (4). New infections that directly generate new lineages are encoded in the boundary conditions for ***n***, succinctly written as a clone-seeding rate

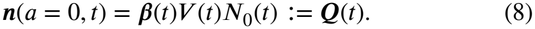

Next, to close Eqs. (1), (7), and (8), we specify the production rate of virus (infectious or noninfectious) by productively infected cells

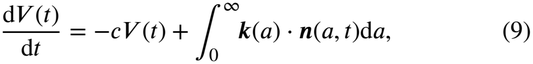

where *V* (*t*) is the total viral load (HIV RNA copies per volume), *c* is the virus clearance rate and ***k***(*a*) = (*k*_1_(*a*), *k*_2_(*a*), *k*_3_(*a*)) is the (possibly age-dependent) vector of virus production rates associated with each infected cell type.

In our subsequent analysis, we will assume *k*_2_ ≪ *k*_1_ and *k*_3_ = 0 since latently infected cells are assumed not to produce virus. Note that if ***ω*** and ***k*** are age- and time-independent, Eqs. (7) and (9) can be integrated over all allowable lineage ages. Then, using Eqs. (6) and (8), our structured population PDE model reduces to the ODE model described by Eqs. (1), (2), and (3).

The full lineage-structured model needs to be initiated from the time of infection. After infection, but before ART, the dynamics are nonlinear and obey Eqs. (1), (7), (8), and (9), which must be solved numerically. We can develop partial analytic solutions by solving Eq. (9) for constant *k*_1_ and *k*_2_. That is,

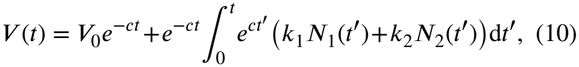

which, along with the solution for *N*_0_(*t*), enables us to determine ***Q***(*t*) in terms of the solutions to ***N***(*t*).

The solution for ***n***(*a, t*) describes characteristics of the evolving population (see Fig. A1 in Appendix B) and can be expressed as

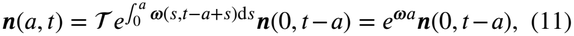

where *T* is the time-ordering operator. The last equality holds if ***ω*** is time-independent from *t* − *a* to *t*. Each integration event represents the founding of a new clone and generates a new trajectory starting at *a* = 0. Along each characteristic, the total population can evolve among all three cell types as they proliferate and interconvert with rates ***ω***. The boundary value ***n***(0, *t* − *a*) is determined from the boundary condition ***n***(0, *t* − *a*) = ***β***(*t* − *a*)*V* (*t* − *a*)*N*_0_(*t* − *a*) given by Eq. (8) and requires *V* (*t* − *a*) from Eq. (10).

Therefore, by numerically solving the ODEs (1), (2), and (3), we can find *N*_0_(*t*) and ***N***(*t*), which can then be inserted into Eqs. (10), (8), and (11) to evaluate the solution ***n***(*a, t*). Note that if *V* (*t*) is measured, Eq. (1) can be explicitly solved for *N*_0_(*t*). With both *V* (*t*) and *N*_0_(*t*) specified, the boundary condition in Eq. (8) can be directly evaluated and the solution in Eq. (11) can be explicitly computed.

### 2.3. Viral integration frequency analysis

Sequencing studies [37, 38] have sampled HIV DNA from different patients between 0.2 and 14.5 years at one to six time points after initiating ART. We use these data in conjunction with our lineage-structured viral dynamics model to estimate underlying model parameters and provide mechanistic insight into the evolution of HIV. However, to construct quantities from the continuous densities ***n***(*a, t*) that can be directly compared to the ranked discrete-clone populations, we first need to find the time windows within which on average one new VIS clone is generated by an integration event. Integrating ***n***(*a, t*) over these time windows allows us to estimate the size of roughly one clone born within said time window. Since **Q**(*t*) is the time-dependent rate of viral genome integration into each of the cell types, without any prior information, it is known only after solving Eqs. (7), (8), and (9). If *V* (*t*)***β***(*t*)*N*_0_(*t*) := ***Q***(*t*) is given or measured, we can integrate 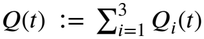 across time windows to estimate the times [*t*_*j*−1_, *t*_*j*_] within which the *j* ^th^ integration event typically occurs. For example, to determine the times of viral integration events after initial virus exposure, we integrate the total rate of productive infection until on average, one integration event occurs: 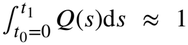. This approximation determines *t*_1_. After *t*_1_, we can integrate until the next time an integration event typically occurs. In general, we define the average total number of integrations up to time *t* by

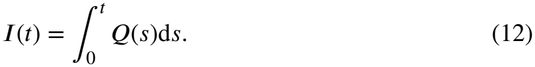

Since *Q*(*s*) > 0, we can invert *I*(*t*) to define *t*(*I*), which can be expressed as

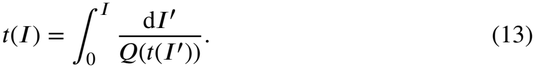

The integration times are then defined by *t*_*j*_ = *t*(*j*), *j* ∈ {1, 2, …}.

Applying the parameter values used to generate Fig. 2, we show the viral integration events in Fig. 3. These events are defined by the times *t*_*j*_ derived from the function *t*(*I*) given in Eq. (13) as shown in Fig. 3(a). The individual integration events are indicated in Fig. 3(b), while the frequency of integrations *ν*_*j*_ = (*t*_*j*+1_ − *t*_*j*_)^−1^ is shown in Fig. 3(c).

**Figure 3:**
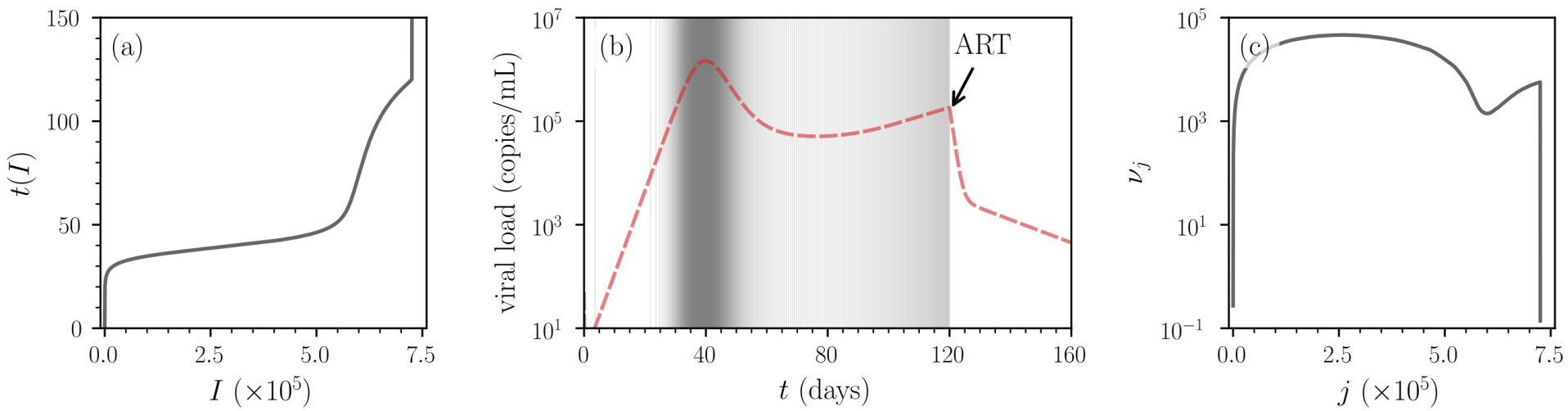
(a) Time as a function of the number of accumulated integration events *I*. (b) Every 1000^th^ viral integration event plotted across time and compared with the viral load *V* (*t*). The frequency *ν*_*j*_ of integration events, represented by a vertical line, increases as the viral load increases before ART, as explicitly plotted in (c). In the shown scenario, ART was started at *T*_s_ = 120 days after the first productive infection, resulting in a rapidly decreasing viral load and integration frequency after *T*_s_.

At some fixed time *T* after infection, either before or after the start of ART at *T*_s_, we evaluate the populations ***N***^(*j*)^ of cells associated with the *j*^th^ integration (the size of the *j*^th^ clone) using

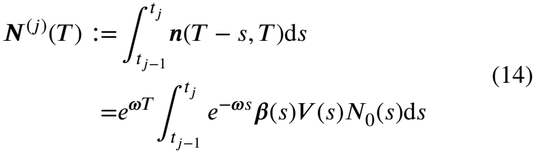

labeled by their ages *T* − *t*_*j*_ (or their times of birth *t*_*j*_). After evaluating all ***N***^(*j*)^(*T*) across all *j* such that *t*_*j*_ ≤ *T*, we can order them according to size and then compare them directly to the ranked clone size data cited in [37–39].

At a specified time *T*, we can also evaluate the total abundance (clone size)

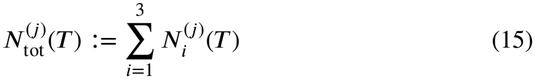

of the VIS with lineage-age *T* − *t*_*j*_, as well as the total abundance of all infected cells at time *T*, 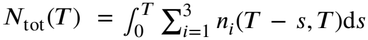. Because sampling volumes were not reported [39], in order to allow comparisons of ranked clone abundance profiles across patients and sampling times without requiring knowledge of the absolute sizes of the sampled populations, we define abundance as clone frequencies relative to that of the largest clone

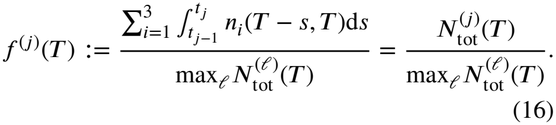

This quantity focuses on shapes of abundance distibutions rather than their magnitudes. Here, the clones *j* are independently defined and ordered by decreasing size for each measurement time *T*. In these expressions, *n*_*i*_(*T* − *s, T*) can be replaced with the *i*^th^ component of its solution (Eqs. 11 and 8) according to

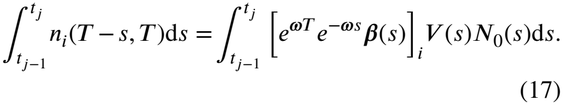

Note that at long times the cell populations are dominated by *N*_3_(*T*) (see Fig. 2(d)) and *f*^(*j*)^(*T*) can be approximated by just using *n*_3_(*T* − *s, T*).

Finally, we note that the preceding approach to new clone formation generates the most likely realization of integration events. Because cells within a clone divide, die, and change type independently, each clone evolves as an independent multitype branching processes. The deterministic model represented in Eqs. (7)-(11) describes expected populations exactly, even when clones are founded by a single cell. The only “mean-field” approximation enters through the dependence of *N*_0_(*t*) and *V* (*t*) on ***n***(*a, t*). However, the numbers of cells and virions are very large and set only the rate at which new clones are created. We model integration events as a nonhomogeneous Poisson process with intensity *Q*(*t*); therefore, the deterministic times *t*_*j*_ of Eq. (13) should be viewed as a typical realization. Before ART, integrations are so frequent that variations in numbers of integrations in a high-rate Poisson process are negligible. Since integrations are rare after initiation of ART, low-rate Poisson fluctuations can be appreciable; however, such on-ART infections account for less than 0.1% of all integrations into long-lived cells and contribute negligibly to the latent reservoir. Nonetheless, these most recent integrations lead to top-ranked clones in the nonproliferative abundance distributions analyzed in the next section in which we present the results of clone abundances at different measurement times, both with and without the bursts of proliferation.

## 3. Results

Here, we implement viral integration scenarios into our lineage-age structured PDE model in order to illustrate how physiological processes can give rise to the observed clonal abundance patterns. Clonal abundances per unit volume of blood are difficult to determine quantitatively because volumes of blood drawn vary from sample to sample and from patient to patient and uncertainties arise in various data-processing steps [37–39]. Thus, we first normalize VIS abundances by the largest clone at a given observation time, thereby emphasizing the relative shapes of the ranked clone abundances. Normalized clone abundances shown in Fig. 4 are derived from raw abundances in Ref. [39] that were sampled from different patients across different time points. The data are described in Appendix C and the qualitative variation in shapes of the normalized abundance distributions is evident. Our model will be used to reveal which factors control different aspects of the abundance distribution. Since patient-specific parameter values are not available, we use the common parameter values in Table 1 to run our model.

**Figure 4:**
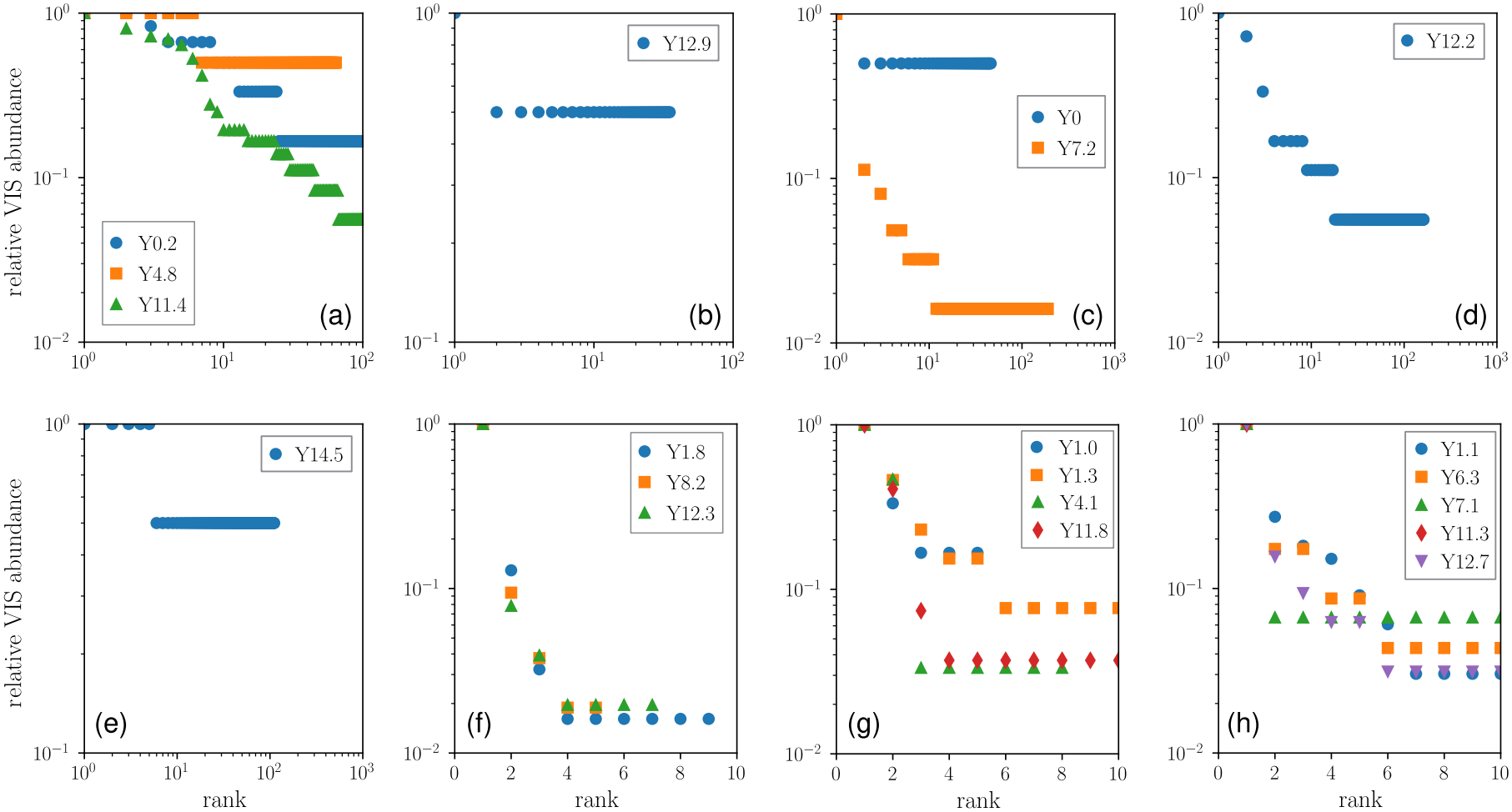
(a–h) Normalized (relative to highest frequency clone) and ranked clone abundance data for patients from Refs. [37] and [38]. The abundances associated with different sampling times (given in years) are indicated by different symbols in each panel. For most subjects, clones with larger numerical ranks have the same (low) abundances due to sequencing of a single cell in the sample. Generally, samples collected longer after ART initiation show a faster drop-off in relative clone abundances with rank. Note the wide range in clone-size multiplicity across different patients, compelling us to use a log rank scale for individuals with high clone-size multiplicity.

### 3.1. Neutral, unactivated clones

As a baseline for comparison, we first generate ranked relative clone abundances in the “neutral” model in which all latently infected T cells do not undergo bursts of proliferation and retain equivalent growth and transition rates.

Figure 5(a,b) shows the normalized expected abundances of the first 10^4^ largest clones at the sampling time points 60, 80, 100, 120, 130, 140, 160, and 180 days, on both log-linear and log-log scales. Note that by 140 days, ART, which was administered at 120 days, has effectively stopped new integrations; thus, the largest clone (generated by the most recent on-ART integration) has had time to decay. Since each integration event leads to a different clone and cells have an overall negative net growth rate, the expected population of an unexpanded clone never exceeds one cell. Our deterministic results depend only on the net rate *µ*_3_ − *r*_3_; however, population fluctuations (or higher moments) depend independently on *µ*_3_ and *r*_3_. If latently infected cells undergo slow homeostatic proliferation (*r*_3_ > 0) balanced by death, an unexpanded clone performs a nearly critical birth–death process, and some clones can grow to several cells even without antigen-driven bursts.

**Figure 5:**
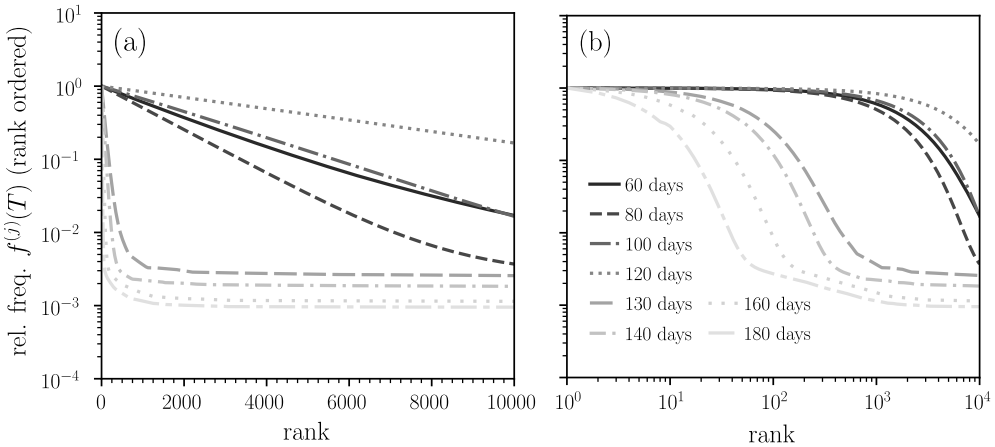
To compare with the observed, normalized rank-abundance profiles in Fig. 4, we divide the predicted clone abundances by the size of the largest clone at each observation time. We normalize the clone frequencies given in Refs. [37] and [38] by the frequency of the largest clone at each sampling time. The normalized abundances of the first 10,000 largest clones at sampling times 60, 80, 100, 120 (the start of ART), 130, 140, 160, and 180 days are selected based on 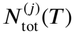 in Eq. (15), with clones sorted in decreasing order of abundance. At times during which there are many integration events, there is always a recently formed clone so the expected population of the largest clones are close to one. At times well after ART, the largest clone has decayed to values ≪ 1. For better qualitative comparison with the data in Fig. 4, (a) and (b) plot the relative frequencies as functions of rank in linear- and log-scale, respectively

Because our units for the clonal populations are number/mL, the abundance in the nonproliferative limit represent expected populations within a 1 mL reference volume. Assuming a well-mixed blood compartment, we use these populations to generate representative ranked clone abundance profiles. Alternatively, if the number of integration sites is limited to approximately 10^3^ − 10^4^ [55] (the typical number of infected cells/mL) then each mL sample statistically repeats VIS populations and assuming 5L of blood, we can interpret 5000 × ***N***^(*j*)^(*T*) as the expected, within-host abundance of clone *j*. The plotted clone abundances include all cell types of each clone. As indicated in Fig. 2(c,d), after ART, the dominant cell type consists of latently infected T cells, so the clones after approximately 140 days consist mainly of latently infected (*N*_3_) cells.

The age-structured lineage model also allows us to explicitly evaluate the age density

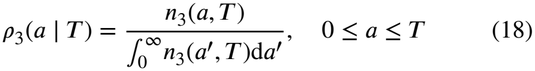

of latently infected T cells sampled at time *T*. Explicit expressions for *n*_3_(*a, T*) and *ρ*_3_(*a* ∣ *T*) are developed in Appendix D. Writing the density in terms of the integration time *τ* = *T* − *a* and normalizing, we obtain

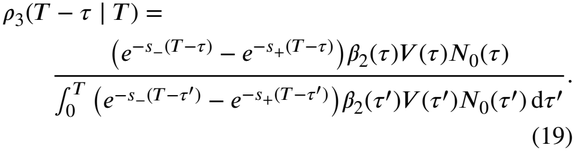

where *s*_±_ are decay rates given by Eq. (5).

Fig. 6(a) plots *ρ*_3_(*T* −*τ* ∣ *T*), which shows that the latent reservoir is dominated by infections occurring after about 1–2 months after the initial infection, which is when the viral load is at its peak [see Fig. 3(b)]. At ART initiation, very young clones are under-represented because ART has essentially blocked the generation of new latently infected cells (*N*_3_) by direct infection and recently infected long-lived cells (*N*_2_) have not had time to convert to them. Fig. 6(b) shows that approximately 50% of the latent reservoir originates from infections occurring within the first 40 days. Long after ART such that *T* − *T*_s_ ≫ 1/(*s*_+_ − *s*_−_), the *T*-dependence cancels, and since *s*_+_ > *s*_−_ > 0,

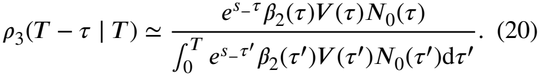

**Figure 6:**
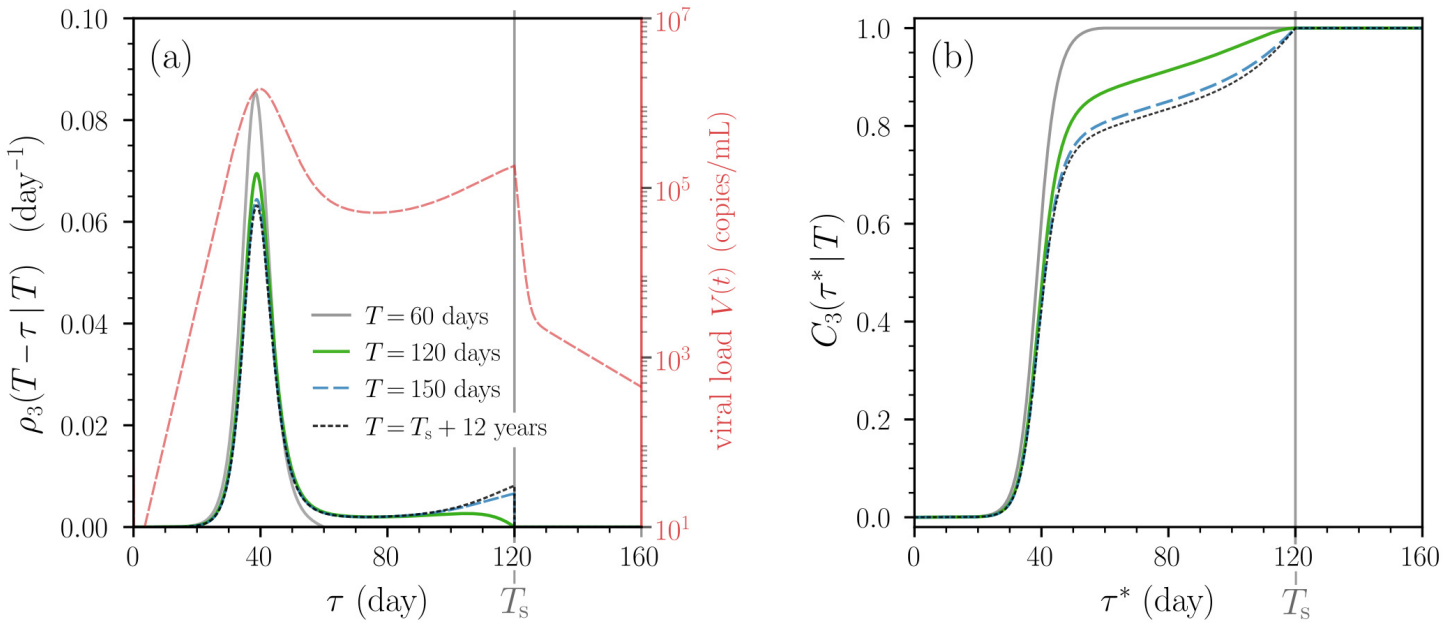
(a) Plot of the density *ρ*_3_ (*T* − *τ* |*T*) of latent cell clones as a function of integration time *τ* for sampling times *T* = 60, 120 (*T*_s_, the ART start time), 150 (*T*_s_ + 30 days), and *T*_s_ + 12 yrs. Long after the start of ART at *T*_s_, the clonal age distribution approaches its stationary value defined in Eq. (20) and set by the pre-ART period dominated by infections occurring about 1–2 months after the initial infection. (b) Plot of the fraction of the latent reservoir clones 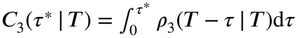 that were seeded before time *τ*^∗^ after the initial infection.

Because contributions to the normalization integral are negligible for *T* > *T*_s_ (*β*_2_(*T* > *T*_s_) and *V* (*T* > *T*_s_) are small), Eq. (20) shows that at large observation times *T*, the clonal age density is independent of *T* and is thus a “frozen” function of *τ*. As we will see, this “fossil record” of the pre-ART infection history *V* (*τ*)*N*_0_(*τ*) is approximately preserved but can be distorted by proliferative bursts in individual clones as discussed in the next section.

### 3.2. Proliferative bursts from immune activation

We now consider clones that can undergo bursts of proliferation due to antigen-induced activation [29, 53]. This type of frequent immune activation depends on the antigen-cognate T-cell receptors (TCRs) which can be expressed on both infected and uninfected T cells. Thus, an antigen activation event may simultaneously trigger proliferation in an uninfected and an infected cell. Since intermittent activation occurs only in a small subset of T cells, we assume that these activation events do not appreciably affect the total T-cell population and will only transiently increase the proliferation rates of cells in the *N*_2_ and *N*_3_ populations. The location at which the HIV genome integrates will be assumed to be independent of both a T cell’s TCR and the probability that the cell is activated.

If we further assume that proliferative bursts are rare enough that they, up to an observation time *T*, do not arise in the same VIS clone more than once, and that each activation event leads to the expansion of a different clone, the rate of activating a type *i* cell (each with a distinct VIS in our model) is proportional to the value of *N*_*i*_(*t*) as determined by Eqs. (1), (2), and (3) (plotted in Figs. 2c,d). The total rate of new activations of type *i* T cells can then be defined as

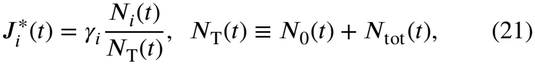

where 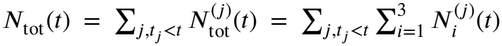 is the total population of infected cells of all types at time *t*. The quantity *γ*_*i*_ describes the frequency at which antigens activate infected CD4^+^ T cells in the subject’s blood compartment and *N*_*i*_(*t*)/*N*_T_(*t*) represents the probability that the cognate TCR is expressed by an HIV-infected type-*i* T cell, which we assume to be independent of infection status and cell type. Since *γ*_*i*_ is calibrated to the number of bursts per subject (Eq. (23)), while the densities ***n***(*a, t*) are per unit volume, burst-derived densities are divided by an effective volume *V*_B_, which we take to be the blood volume, *V*_B_ = 5000 mL. Normalized quantities such as *f*^(*j*)^(*T*) and 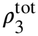 do not depend on *V*_B_.

The values of *γ*_*i*_ can be empirically constrained by assuming immune activations arise independently so that the number of significant proliferation events observed in a subject at time *T* after initial infection follows a Poisson distribution

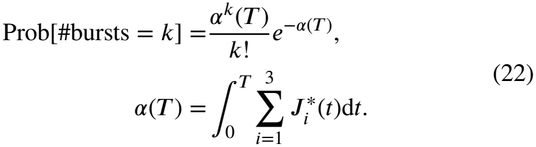

From the data considered here, the typical number of measurable clones is ∼ 10 − 10^2^. If we assume that most activation events lead to proliferative bursts that result in clone expansions that are sufficiently large to be sampled and detected, we can set the mean of the Poisson distribution to the number of observed clones. Thus, we expect values of *γ*_*i*_ to be consistent with

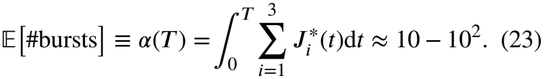

We can also apply the same ideas used to compute integration times (Eq. (12)) to estimate the sequence of most probable antigen-activated proliferative burst times 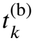 according to

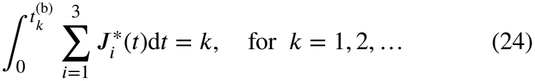

While the overall populations ***N***(*t*) can be used to generate typical instances 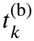 of T cell activation and proliferative bursts, we still need to find the abundance of activated clones before they are sampled. Since the total cell population of each clone 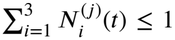 (because without proliferative bursts all populations decay), we can interpret 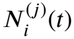 from the nonproliferating model as the probability that there is a cell of type *i* in clone *j* at time *t*.

Each activation event in cell type *i*, occurring at the representative times defined by Eq. (24), arises in a cell with a different VIS. The activation of any VIS clone *j* leads to an increase in 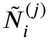, the number of *activated* type-*i* infected cells belonging to clone *j* at time *t*. Even though additional infected cells of type *i* = 1, 2 further contribute to the production of new virus, our infinite sites approximation assumes these viruses, if they infect cells in the uninfected T-cell population *N*_0_, they would generate exclusively *new* clones that contribute only to the “background” infected T-cell population ***N***(*t*). Define type-*i* cells in clone *j* that have been activated at time 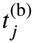 by 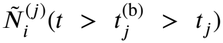. The evolution of 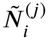 then follows

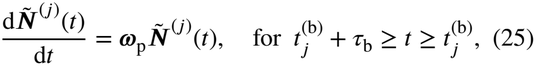

where we have assumed the bursts of proliferation last for *τ*_b_ after initial activation. Activation-induced proliferation of a given VIS clone does not generate new clones (represented by ***Q*** in Eq. (2)). Therefore, post-activation proliferation is described by Eq. (2) except with ***Q*** = 0 and ***ω*** replaced by ***ω***_p_, the matrix of rates associated with activated and proliferating cells. For example, in the proliferative burst time window *τ*_b_, small proliferation rates *r*_*i*_ in ***ω*** (that lead to an overall negative growth rate) would be replaced by larger values *R*_*i*_ > *r*_*i*_ in ***ω***_p_; moreover, cell-type transition rates such as *ω*_31_ may also increase under proliferating conditions.

The “initial” condition (just before activation) for Eq. (25) is 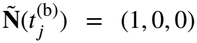, (0, 1, 0), or (0, 0, 1), depending on whether the activated cell is of type *i* = 1, 2, or 3. An infected cell activated at time 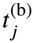 is of type *i* with probability 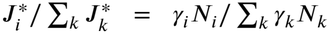, evaluated at 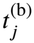. These probabilities can be constructed by using the solution to *N*_*i*_(*t*) from Eqs. (2) and (3). Averaging over the type of the activated cell, we set

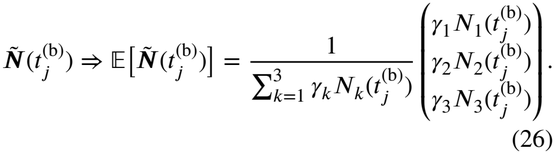

To simplify the analysis of our model, we impose the additional assumption that proliferative bursts of latently infected T cells are sufficiently small and do not otherwise directly give rise to increased viral synthesis, either through increased production by *N*_3_ cells, or through increased transition rates to *N*_1_ or *N*_2_ cells, *ω*_31_ and *ω*_32_. This “decoupling” is known to hold during homeostatic proliferation [61, 62] and is expected to be accurate at least for antigen-induced proliferative bursts that occur during ART where viral loads are quickly suppressed. Alternatively, one can interpret ***ω*** and ***β*** as effective parameters that self-consistently average over rare proliferative bursts. Thus, we assume Eqs. (2) and (3) accurately represent infected cell populations and viral loads even in the presence of intermittent proliferation.

An estimate of the clone size at the end of a given burst can be found by solving Eq. (25) for any clone *j*, which yields

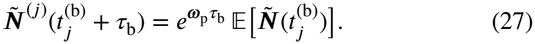

After the end of the proliferation period, the rate matrix reverts to ***ω*** and the clone evolves according to the nonproliferative model

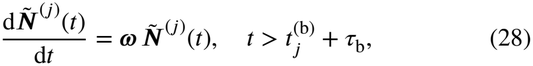

with initial condition given by Eq. (27). Thus, the abundance at time 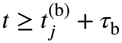 of clone *j*, activated at time 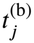, is

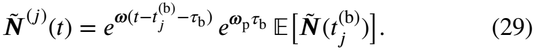

Since ***ω*** and ***ω***_p_ do not commute, the rightmost exponential acts first: the clone first proliferates for a time *τ*_b_ and then evolves with the nonproliferative rates.

A sample of a clone after a burst contains all of its cells, 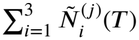, and the normalized (to the largest clone) abundance of clone *j* among *N*_b_ bursts is

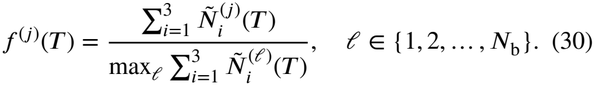

A schematic of the burst process for individual clones is shown in Fig. 7. We can construct a possible clone abundance profile by choosing a set of proliferation times 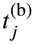 (*e*.*g*., by using Eq. (24)). Then, (i) use Eqs. (1), (2), and (3) to evaluate 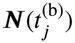 and form the initial condition 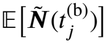, (ii) solve Eq. (25) and evaluate the solution Ñ at 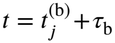, and (iii) use 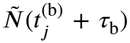 as the initial condition to solve Eq. (28) for the abundance 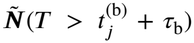 of a clone measured at time *T* that was activated at time 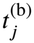.

**Figure 7:**
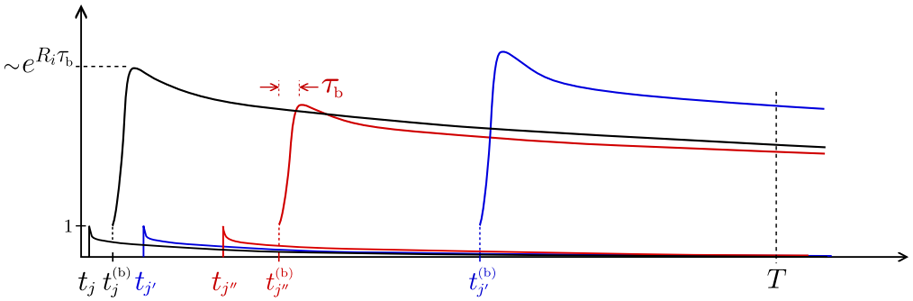
A schematic (not to scale) of the antigen-induced T-cell proliferation process shows three clones formed at times *t*_*j*_ (black), 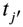 (blue), and 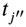 (red), which are activated at times 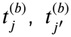 and 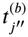respectively. The proliferative bursts shown have different times after clone formation 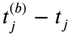 and magnitudes that lead to different abundances at the sample time *T*.

Figure 8 shows the relative clone abundances predicted from Eq. (30), ranked by size. We assume *γ*_*i*_ = *γ* is the same for all cell types *i* and ***ω***_p_ = ***ω*** except that the latently infected cell effective proliferation rate is changed from *r*_3_ = −0.000375/day (assuming *µ*_3_ = 0) to *R*_3_ = 2/day, and kept at this value for *τ*_b_ = 2, 8 days. Because we plot the normalized (and ranked) clone abundances *f*^(*j*)^ (Eq. (30)), they are independent of *τ*_b_ as long as the observation time *T* is well past the last 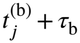. Thus, clone abundance patterns can be sensitive only to heterogeneity in burst durations associated with post-ART latent cell activations.

**Figure 8:**
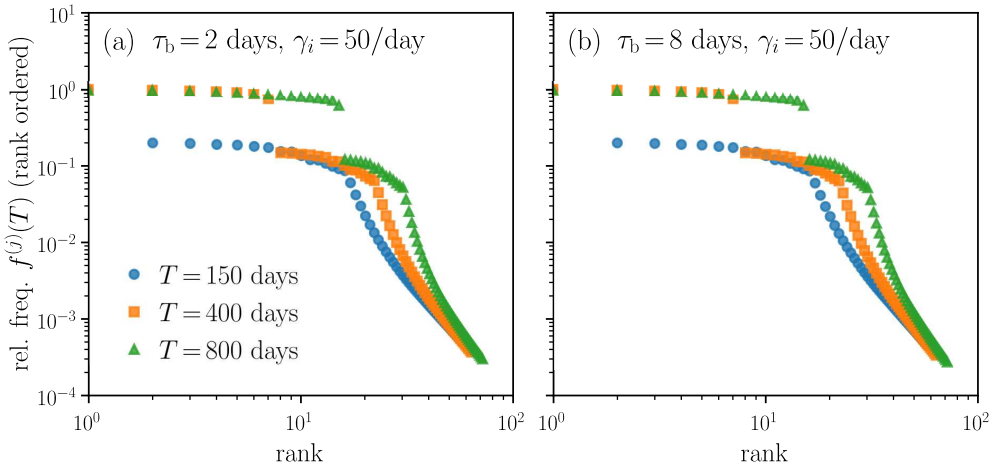
Normalized clone abundances *f*^(*j*)^(*T*) ranked by decreasing magnitude for *τ*_b_ = 2, 8 days at fixed *γ* = 50/day. Here, we explicitly show that when *τ*_b_ is increased, normalized clone frequency patterns do not change. As in all our examples, ART is started 120 days after infection.

Figure 9 shows normalized clone abundances for fixed proliferation duration *τ*_b_ = 4 days but with different activation rates *γ*_*i*_ = *γ* = 30/day and 60/day. Above a certain value, increasing the rate of activation only increases the number of sampled clones. At each rank > 1, the relative clone populations are larger because the more frequent bursts allow for more recent bursts corresponding to each rank. This generates a normalized abundance distribution that appears shifted upwards and extending further to larger rank. Note that our model generates a ubiquitous drop-off in normalized clone abundance (as a function of rank) at sample times *T* after the start of ART at *T*_s_ = 120 days. This drop-off occurs at an abundance rank corresponding to clones generated by earlier, pre-ART proliferation events. The populations of such clones have had more time to decay, even under ART. At longer times, there will have been more recent activations of latently infected cells, resulting in more higher abundance clones and an abundance drop-off that occurs at higher rank.

**Figure 9:**
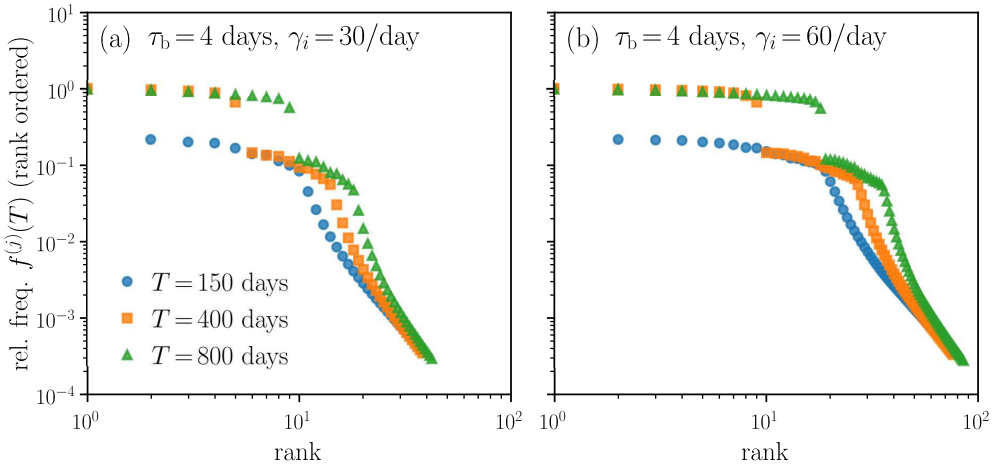
Ranked normalized clone abundances *f*^(*j*)^(*T*) for *γ*_*i*_ = 30/day and *γ*_*i*_ = 60/day. Normalized abundances at each rank increase with *γ*.

While these theoretical predictions are based on a continuum model, the actual data (Fig. 4) are typically severely undersampled and much like our binning to find the times of integration events, we must modify our continuous abundances to reflect the discrete abundances. Abundances were first rescaled so that the maximum value in each sample matched the observed empirical maximum count. The rescaled values were then assigned to discrete count levels using a fixed set of bin edges, with each interval corresponding to an integer count. Values below the lowest threshold (0.01) were treated as undetectable and excluded. The remaining thresholds were set to 1.5, 2.5, …, 35.5. The resulting counts were sorted in descending order to construct rank–abundance distributions and normalized by the maximum count to obtain relative abundances.

Fig. 10 shows the binned predictions plotted together with the measured abundances shown in Fig. 4(a). The shapes of the normalized abundance distributions and the discrete number plateaus are sensitive primarily to the binning cutoffs and the activation rates *γ*_*i*_; values were chosen to be consistent with estimates of T cell turnover in HIV-1-infected individuals [86].

**Figure 10:**
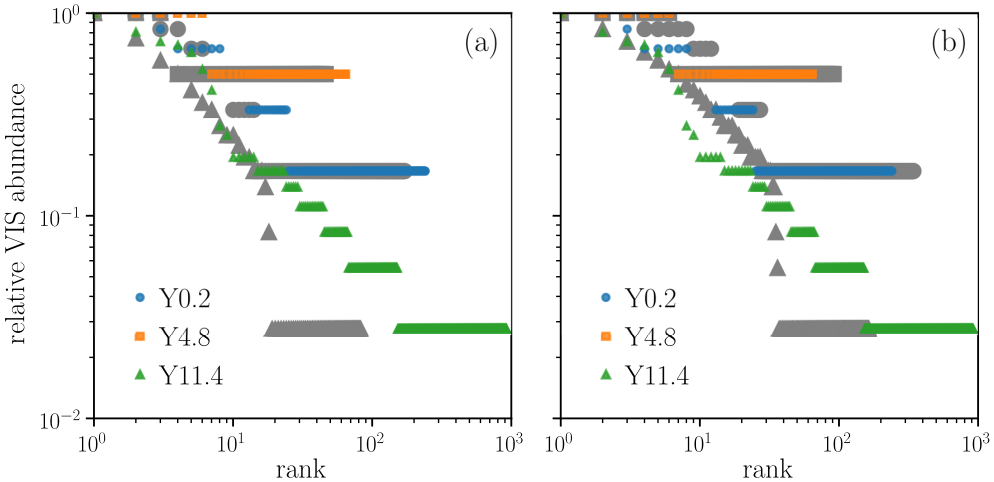
Ranked normalized clone abundances *f*^(*j*)^(*T*) after applying a binning procedure reflecting sampling and discrete counts. In this figure *γ*_*i*_ was assumed different and decreasing with cell type *i*. (a) Measured clone abundances (colored symbols) from Fig. 4(a) and binned abundances predicted from our model with *γ*_1_ = 200, *γ*_2_ = 100, and *γ*_3_ = 20/day (gray symbols). (b) Binned predicted abundances with larger immune activation rates *γ*_1_ = 400, *γ*_2_ = 200, and *γ*_3_ = 40/day. Larger activation rate pushes the distribution to the right (higher clone ranks). Here, *τ*_b_ = 4 days.

Finally, we can evaluate the observed clone lineage-age density in the presence of proliferative bursts by evaluating

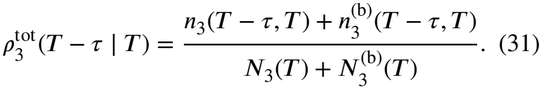

Here, the terms with superscript “(b)” indicate quantities arising from proliferative bursts. These terms can be further decomposed as shown in Appendix D. For the typical parameter values in our model, the distribution 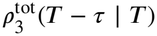 is nearly indistinguishable from *ρ*_3_(*T* − *τ* ∣ *T*) (without bursts) when *T* > *T*_s_.

### 3.3. Stochastic effects: burst timing, demographic noise, and sampling

Our modeling approach and results thus far are deterministic; they describe expected clone abundances under a mean-field approximation. However, each patient represents a single realization of a stochastic process and clone size measurements are only small samples of that realization. Here, we consider the effects of three sources of randomness.

#### Timing of proliferative bursts

Since the working assumption is that activations occur independently, the number of bursts up to time *T* is Poisson-distributed with mean and variance *α*(*T*). The coefficient of variation (standard deviation divided by mean) 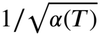 is about 10% for *α* ≈ 100. The burst times 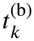 defined by Eq. (24) are typical values. For an approximately constant activation rate 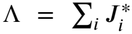, the time since the *k*^th^ most recent burst is Gamma-distributed with mean *k*/Λ and standard deviation 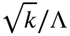. Because latently infected cells decay slowly, this timing uncertainty changes the size of the *k*^th^ most recently expanded clone only by a factor of order 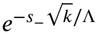. Using our parameters (Λ ≈ 0.02/day for latent-cell activations during ART) results in a less than 10% variation in the sizes of the larger, young clones.

#### Demographic noise during proliferation

A burst of proliferation starts from a few activated cells (or a single one) and undergoes a birth–death process for duration *τ*_b_. For proliferation rate *R*_3_ and negligible death rate *µ*_3_, the clone size at the end of the burst is geometrically distributed.

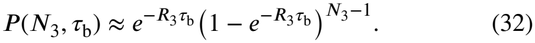

After the burst, a clone of *N*_3_ ≫ 1 cells decays essentially deterministically, with relative fluctuations of order 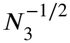. Randomness in burst size is sensitive mostly to the first few divisions after activation, when the clone contains very few or, probabilistically, less than a single cell. The random times of cell division at early times can impart large relative fluctuations in clone size. However, once the clone is large, it grows (and subsequently decays) almost deterministically and the cell population at the end of the burst scales as 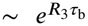. The proportionality is set early in the burst by precisely when the short time fluctuations are caught as the process converges to that of deterministic dynamics. Therefore, even if much of the clonal expansion occurs under deterministic growth, early demographic noise can lead to clones that differ in size by a few fold. The expected population from a single cell bursting has expected size 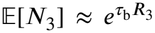 and variance 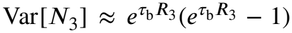. Thus, the size distribution of a burst-expanded clone has a coefficient of variation 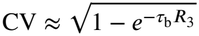 which is of order one and independent of *τ*_b_ for *τ*_b_ ≫ 1/*R*_3_. This variability is larger than that arising from the variability in activation times. If all bursts last the same duration *τ*_b_, a common factor 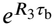 cancels after normalization so the independence of the normalized abundances from *τ*_b_ (as seen in Fig. 8) persists even in the presence of demographic noise.

Figure 11 illustrates how activation timing and demographic noise shape the latent reservoir in a single individual. On average, proliferative bursts leave the age density of latently infected cells unchanged since bursts are blind to integration time and once the age profile has frozen, amplify all integration times in proportion to their existing frequency. Demographic noise amplifies this effect by allowing a few clones to dominate the reservoir. The cumulative distributions therefore scatter around their expectation as shown in (b), more strongly for larger bursts (*τ*_b_ = 6 days vs. 4 days). Noise (primarily demographic) also reshapes the ranked abundances of expanded clones as shown in Fig. 11(c). As discussed in Figs. 8 and 9, the drop at rank 40 is due to ART and the proliferation of relatively shorter-lived *N*_2_ cells. The mean size of all expanded clones grows by the same factor so their sizes differ only through the slow decay since activation. With demographic noise, the ranked abundances fall below 1% within a few tens of ranks and the ordering of clones by size only weakly reflects the order in which they were activated. Thus, the integration-time “fossil record” of pre-ART infection is preserved on average but can be substantially distorted in any one person, while ranked clone abundances record neither the pre-ART dynamics nor precisely the history of activations during ART. Variability in *R*_3_ and *τ*_b_ across different activations will further distort the relative clone abundances beyond that shown in (c).

**Figure 11:**
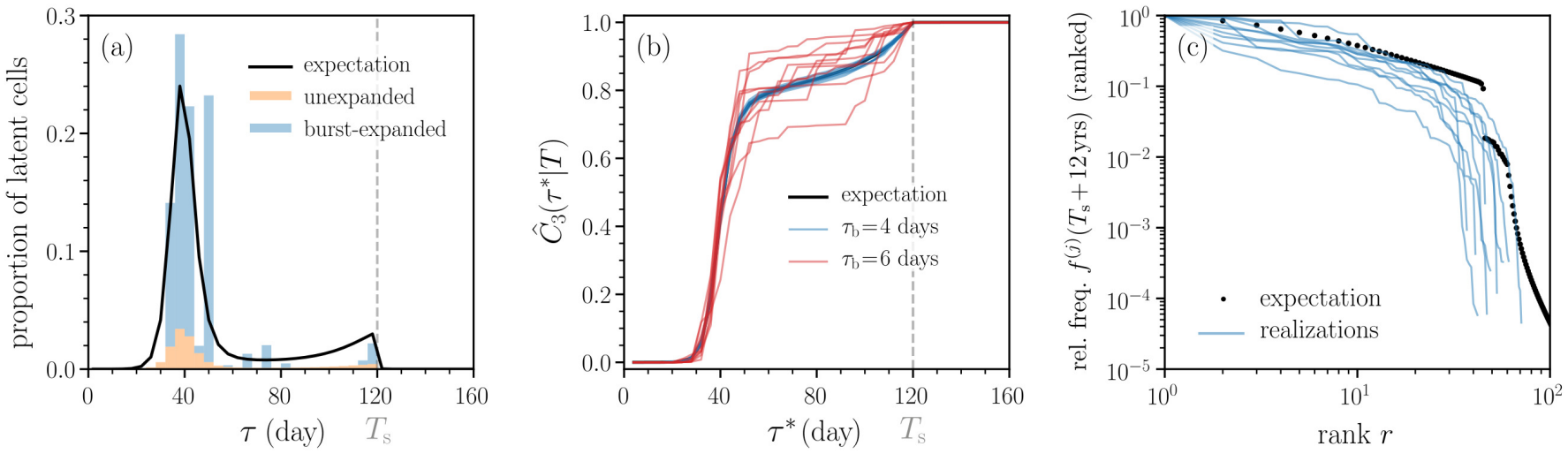
Stochastic realizations of the latent reservoir in the presence of proliferative bursts, sampled at *T* = *T*_s_ + 12 years with *γ* = 50/day, *R*_3_ = 2/day, and *V*_B_ = 5000 mL. Each realization includes Poisson-distributed activation times, the type and integration time of each activated cell, and demographic noise during the proliferative burst. Unexpanded cells are represented by their expected density. Vertical dashed gray lines in (a) and (b) mark the start of ART at *T*_s_ = 120 days. (a) One realization for *τ*_b_ = 6 days: fraction of latently infected cells per 4-day integration-time bin, contributed by unexpanded cells (pink) and burst-expanded clones (blue). The black line shows the expected fraction of latently infected cells in each bin, *i*.*e*., the expected age density 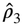 integrated over the 4-day bin, obtained by averaging over activation times, the types and integration times of activated cells, and burst sizes. It is indistinguishable from the age profile without bursts. (b) Cumulative fraction Ĉ_3_(*τ*^∗^ ∣ *T*) of latently infected cells with integration times before *τ*^∗^. The expectation is shown in black and ten realizations each for *τ*_b_ = 4 days (blue) and *τ*_b_ = 6 days (red). Larger bursts concentrate the reservoir in fewer clones, so realizations scatter more widely around the expectation. (c) Ranked normalized abundances *f*^(*j*)^(*T* = *T*_s_ + 12 yrs) of burst-expanded clones for *τ*_b_ = 4 days. Black dots indicate mean abundances while blue curves show ten realizations with Poisson activation times and demographic noise in burst sizes. Demographic noise makes the ranked abundances fall off much more steeply than predicted from mean burst sizes.

#### Sampling

Finally, sequencing captures only a small number *S* of proviruses. Each sequenced provirus belongs to clone *j* with probability 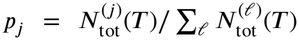, where 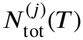 is the total number of cells of clone *j* at sampling time *T* derived from Eqs. (14) and (15). For burst-expanded clones, the probability is proportional to 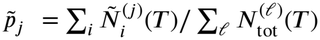, where the normalization is a sum that runs over all clones, expanded and unexpanded.

The counts *s*_*j*_ of clone-*j* sequences in a sample follow a multinomial distribution with parameters *S* and {*p*_*j*_} [87, 88]. Since *S* is much smaller than the number of infected cells, draws are effectively independent and when each *p*_*j*_ is small, the counts are approximately Poisson-distributed with means *Sp*_*j*_ [87]. Clones with *Sp*_*j*_ ≪ 1 are rarely detected and, when detected, are usually represented by singletons, producing the plateau of them at high rank seen in the data. Since abundances are normalized by the largest observed clone count, the height of the singleton plateau is *f*^(*j*)^(*T*) ∼ 1/max_*k*_*s*_*k*_. Thus, both the height and extent of the plateaus depend on sampling depth in addition to the underlying clone abundance distribution. The binning procedure used in Fig. 10 replaces each count by its deterministic expected value and the subsequent cut-off is a simple proxy for this sampling step.

## 4. Summary and Conclusions

We have developed a structured population model for the generation and evolution of HIV integration-site clones in infected T cells. Each clone consists of the descendants of a single infected cell and is identified by its viral integration site (VIS), which is preserved upon proliferation. The model rests on three assumptions: (i) each cell carries at most one integrated provirus, (ii) integration sites are numerous enough that each integration founds a new clone, and (iii) VISs are neutral, so that infected cells of the same type have the same proliferation, death, and transition rates irrespective of where the virus has integrated. Integrations are generated by the viral load before and during ART, and clones subsequently grow, decay, and interconvert among productively infected, long-lived, and latently infected cells (Fig. 1). Because cells within a clone act independently, our equations describe the expected composition of each clone exactly, even for clones founded by a single cell.

The parameter values in Table 1 used for the simulations list only one of several possible choices. For example, we have assumed *β*_3_ = 0, which implies that latently infected cells do not arise by direct viral infection of target cells but rather by a transition from long-lived infected cells. Other models assume *β*_3_ > 0 and ignore latently infected cells arising from long-lived infected cell, although both routes are possible. Also, because our model assumes ART is extremely effective, we choose to ignore immune system effects, such as viral neutralization by autologous antibodies and the killing of infected cells by cytotoxic T cells that may still play a role in viral control [89, 90].

Within our model framework, the sizes of large clones are set by antigen-driven proliferative bursts (Fig. 7). A burst of duration *τ*_b_ expands a clone by a factor of order 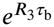, after which the clone decays slowly. Since the rate of activation of latently infected cells is proportional to their number, a larger latent reservoir, for example due to delayed ART initiation, leads to more frequent expansions. The normalized and ranked clone abundances depend on the activation rate, which sets the number of expanded clones, but not on the burst duration, which only rescales all expanded clones by the same factor (Figs. 8 and 9).

The expected clone abundances, however, are not what a single patient’s data show. Each burst starts from a single activated cell, so that its final size is broadly distributed, with a coefficient of variation close to one. This demographic noise dominates the variability arising from the random timing of activations. It makes individual rank–abundance curves considerably steeper than those computed from mean burst sizes, lets a few clones dominate the reservoir, and largely scrambles the correspondence between the size of a clone and the time of its activation. Combined with sparse sampling of proviruses, these fluctuations imply that matching an observed rank–abundance curve is underdetermined: many different histories of T-cell activation can give rise to similar patterns of clonal abundance.

Our model also distinguishes two kinds of information contained in integration-site data. The integration times of latently infected cells form a “fossil record” of pre-ART infection. Long after ART initiation, their distribution is frozen and set by the pre-ART infection history [Eq. (20), Fig. 6], and antigen-driven bursts, which are blind to integration time, leave it unchanged on average. Clone sizes, in contrast, record when and how strongly a clone was expanded, mostly during ART, together with demographic chance, but not when it was founded. Because a few large clones contain most latently infected cells, the age profile observed in any one individual can deviate substantially from its expectation (Fig. 11). The fossil record is therefore best read from unique integration sites, or from many individuals, rather than from all sequenced proviruses.

Several extensions are natural within the same framework. Recent measurements of turnover rates of additional T cell subpopulations [91] can be incorporated into models that more precisely resolve long-term T cell-HIV dynamics. Integration near oncogenes or other regions that promote proliferation, the preferential survival of intact proviruses in transcriptionally quiescent regions [49–51, 92], and clone-level heterogeneity in antigen specificity, which has been shown to explain observed clonal size distributions [93], can all be incorporated by dividing clones into a few classes with different activation rates *γ*, proliferation and transition rates ***ω***_p_, or burst durations *τ*_b_. The infinite-sites approximation can be relaxed by tracking multiple integrations at the same site [94], which will be important when matching raw, unnormalized clone abundances, and sampling can be modeled explicitly to allow direct statistical comparison with sequencing data.

More broadly, our results suggest that population-level quantities, such as the normalized expected distribution of viral integration times, retains information about the pre-ART infection history even after antigen-driven proliferation. Under the assumption that activation and proliferation are independent of integration time, this distribution remains approximately invariant to proliferative bursts occurring long after ART, although differences can arise across individual realizations. However, individual clone frequencies remain strongly influenced by the stochastic history of antigen-driven proliferation. In addition to the stochastic effects discussed in Section 3.3, viral dynamic parameters are expected to be different in different people with HIV as they are most likely infected with different variants of HIV and have unique immune systems shaped by their history of antigen encounters and other factors influencing their health.

Recently, a stochastic model has been proposed to examine whether HIV persistence arises from the natural dynamics of memory CD4^+^ T cells using longitudinal samples collected years apart [88]. More frequent longitudinal sampling from the same individuals, combined with explicit modeling of antigen-driven proliferation, would allow tracking of individual clones as they expand and decay, and could help separate the contributions of antigen-driven proliferation and integration-site effects.

## Acknowledgements

LB acknowledges financial support from the Swiss National Fund (grant number P2EZP2_191888) and hessian.AI. ASP acknowledges financial support from NIH grant P01-AI169615 and R01-OD011095. TC is grateful for support from UCLA-CDU CFAR grant (no. AI152501) and from a Simons Travel Award. This work was performed in part at the Aspen Center for Physics, which is supported by NSF grant PHY-2210452.

## Data availability

Codes used to generate results from our model are publicly available [70].

## APPENDIX

### A. Total population model and multiphasic decay

Here, we present the basic ODEs associated with our structured population model. When all rates are age-independent, the PDEs (7) can be integrated over all ages (infection times) and the boundary conditions (8) applied to find

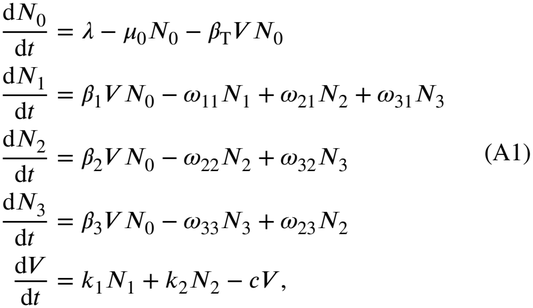

where in our system, *ω*_11_ ≈ *µ*_1_, *ω*_22_ ≈ *µ*_2_ − *r*_2_ + *ω*_21_ + *ω*_23_, and *ω*_33_ ≈ *µ*_3_ − *r*_3_ + *ω*_31_ + *ω*_32_. These equations describe the pre-ART processes depicted in Fig. 1. With the correspondences by *N*_0_ ⇔ *T* (uninfected T cells), *N*_1_ ⇔ *T* ^∗^ (productively infected CD4^+^ T cells), *N*_2_ ⇔ *M*^∗^ (“long-lived” infected cells), and *N*_3_ ⇔ *L* (latently infected lymphocytes), Eqs. (A1) represent a slightly generalized version of a previously studied model [2, 19] that includes transitions among the infected cell types (which are typically very rare).

After administration of ART, the infection rates *β* → (1−*ϵ*)*β*. If ART is perfectly efficacious (*ϵ* = 1), the nonlinear terms *V* (*t*)*N*_0_(*t*) vanish, rendering the model linear. The solution for *N*_0_(*t* ≥ *T*_s_) is

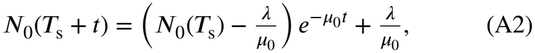

while the expression for ***N***(*t* ≥ *T*_s_) can be found by using Laplace transforms: Ñ (*s*) = (*s*𝟙 − ***ω***)^−1^***N***(*T*_s_) where ***N***(*T*_s_) = (*N*_1_(*T*_s_), *N*_2_(*T*_s_), *N*_3_(*T*_s_)) is the vector of cell populations just before ART that can be found by numerically solving Eqs. (A1) for 0 ≤ *t* ≤ *T*_s_. Inverting the Laplace transform, we find

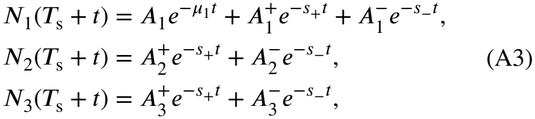

where the coefficients are

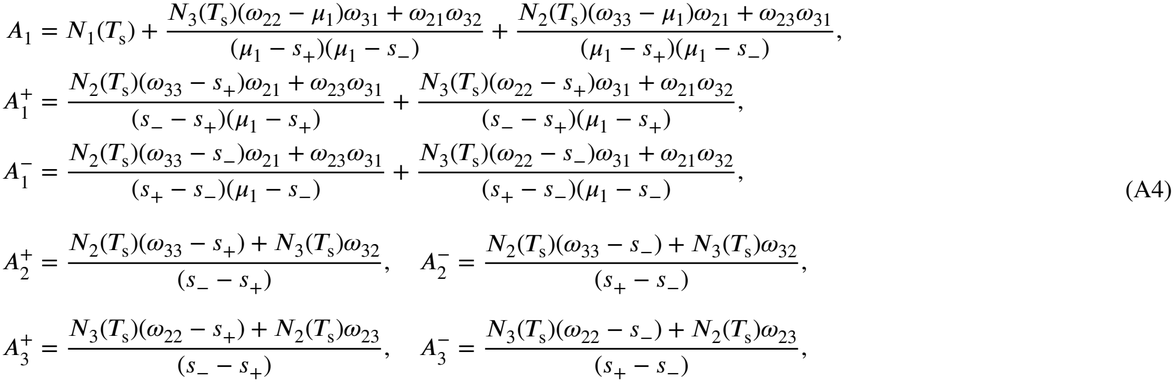

and

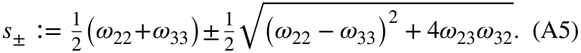

Note that since *ω*_33_ and *ω*_22_ contain +*ω*_32_ and +*ω*_23_ terms, respectively, *s*_±_ > 0 provided *µ*_2_ −*r*_2_ +*ω*_21_, *µ*_3_ −*r*_3_ +*ω*_31_ > 0.

From the results for Ñ_1_(*s*), Ñ_2_(*s*), we can construct 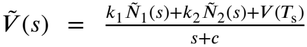, which exhibits four decay rates

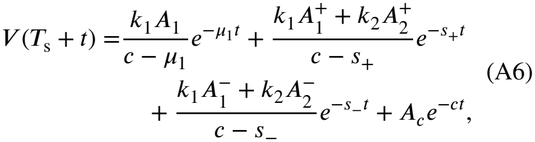

where

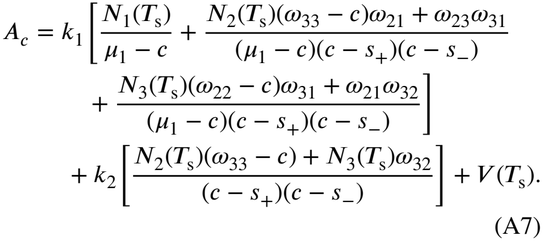

A specific limit of this model was developed in Ref. [2] where the subpopulations were labeled *N*_0_ ⇒ *T, N*_1_ ⇒ *T* ^∗^, *N*_2_ ⇒ *M*^∗^, and *N*_3_ ⇒ *L* and the rates *µ*_1_, *µ*_2_, *µ*_3_ are labeled *δ, µ*_M_, *µ*_L_, respectively. In this previous model, the only nonzero transition rate included was *ω*_31_ which was denoted *a*, the viral dynamics under ART followed a multiphasic decay described by

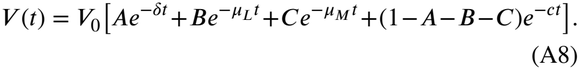

**Figure A1:**
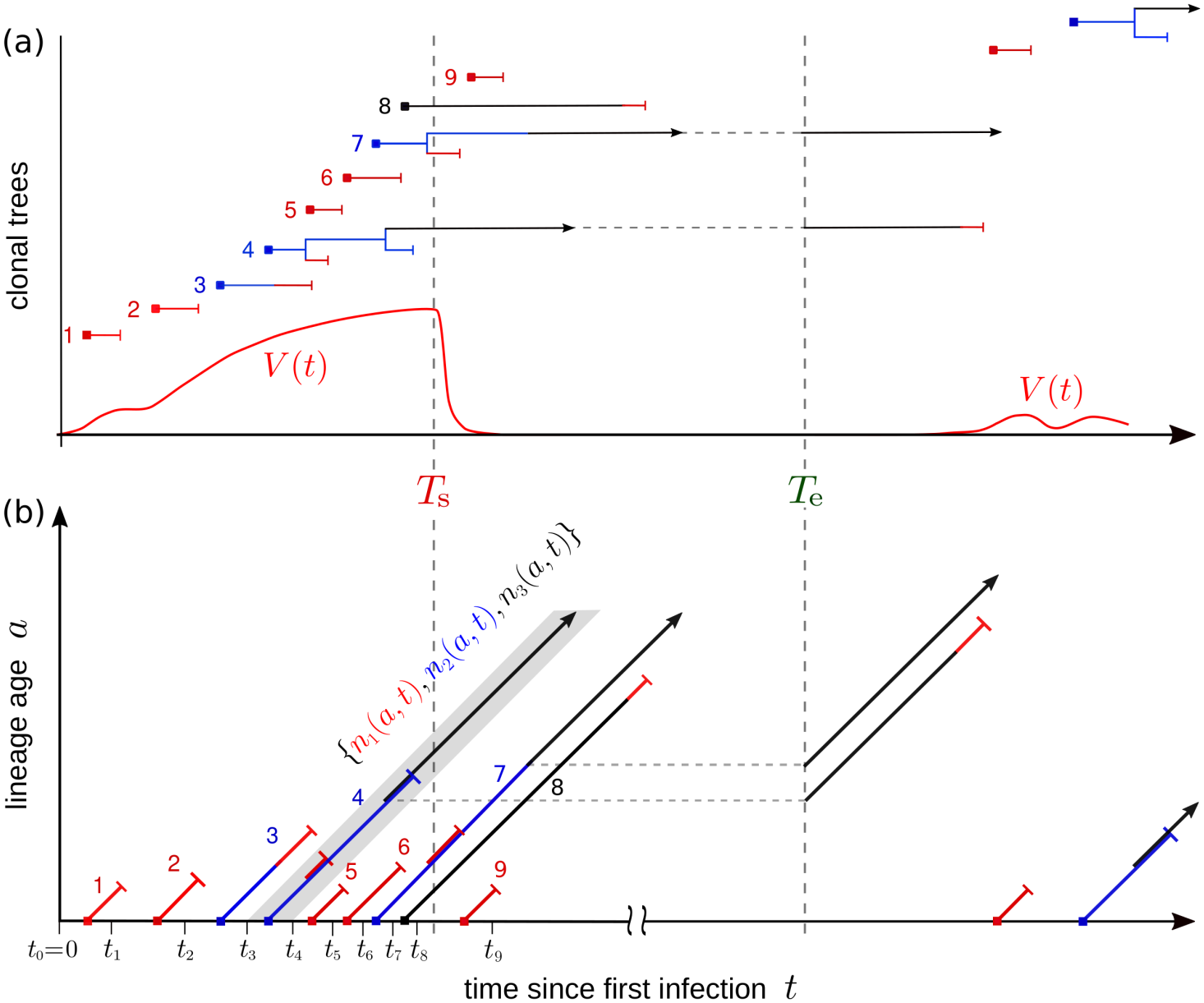
Schematic of the clone formation process. (a) Cell lineages arising from distinct-VIS integration events are defined by their founding (integration) times. The founder cell type is indicated by the color nomenclature defined in Fig. 1 (red, infected T cells; blue, long-lived T cells; black, latently infected T cells). Interconversions between cell types within a given VIS clone are shown by changes in color that can arise spontaneously or through cell division in which one daughter acquires a different state. Proliferation-mediated transitions are described by rates *ω*_2*j*_ ⪅ *r*_2_ ≈ 0 and *ω*_3*j*_ ⪅ *r*_3_. The start and end times of ART are denoted *T*_s_ and *T*_e_, respectively, and the viral load *V* (*t*), which can be found by solving Eq. (9) or (3), is shown by the red curve. Since viral load is undetectable shortly after ART, nearly all VIS clones are generated in the period prior to ART, or after rebound. In this example, latently infected cells from clones 4 and 7 survive past *T*_e_. (b) Characteristics of the solution ***n*** = (*n*_1_(*a, t*), *n*_2_(*a, t*), *n*_3_(*a, t*)) corresponding to each clone shown in (a). From the analysis described in Section 2.3, each integration event occurs when the infection rate is integrated over an appropriate time window. Each trajectory represents a unique clone that formed over the time window (*t*_*j*−1_, *t*_*j*_). Cells that derive from the integration event occurring over this window are defined as a clone, labeled by *j*. Different cell types in each clone can die, proliferate, and/or interconvert, represented by different-colored line segments along each trajectory. For example, trajectory 7 shows a long-lived infected founder cell (blue) proliferating to produce one short-lived daughter cell (red) before the remaining daughter cell transitions to a latently infected cell (black).

Our model allows for transitions between long-lived cells and latent cells, as well as reactivation of infected long-lived and latent cells. These transitions preserve four decay rates for the viral load, but render their forms more complex as shown in Eq. (A6). We used aggregated viral load data to constrain our generalized four-decay-rate viral load model for *t* ≥ *T*_s_, providing a way to place reasonable bounds on the parameter values shown in Table 1.

### B. Characteristics

Our infinite sites structured population model (Eq. (7)) can be depicted by trajectories of individuals from the population distribution ***n***(*a, t*). Fig. A1 illustrates a realization of cell populations within each T cell type. Each new infection event along the *x*-axis generates a new clone.

### C. Viral-integration site data

The VIS data that we analyze in this paper are taken from the datasets provided by Maldarelli et al. [38] and Wagner et al. [37]. In both studies, sequencing methods were used to determine how the population of particular VISs evolve in time. The data of Ref. [37] is based on HIV DNA samples that were taken from three HIV-infected patients at three to six different time points between 1.0 and 12.7 years after initiating ART. In this dataset, there are 65 unique VISs and the total number of sampled integration sites is 534. In Ref. [38], HIV DNA was sampled from five HIV-infected study participants between 0.2 and 14.5 years at one to three time points after initiating ART. In this dataset, there are 2410 sampled integration-site observations, corresponding to 1726 distinct integration sites. Reeves et al. [39] further analyzed these two datasets and found that between 1% and 16% (mean: 7%) of sequences belong to the same sequence clone. In terms of total HIV DNA, certain sequences at a given sampling time point dominate the sequence pool. In each sample, the largest observed clone contained between 2 and 62 sequences (mean: 11) which corresponds to about 3 to 26% (mean: 9%) of all sequences [39].

### D. Lineage-age density

Using Eqs. (11) and (8), the latent-cell density *n*_3_(*a, T*) is the third component of *e*^***ω****a*^***Q***(*T* − *a*). That is,

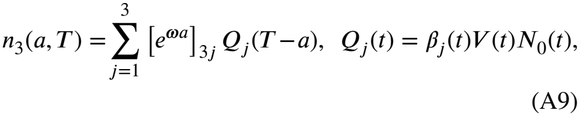

where *V* (*t*) and *N*_0_(*t*) are found from solving Eqs. (1), (2), and (3). Here, [*e*^***ω****a*^]_3*j*_ (row 3, column *j* of the matrix exponential) is the expected number of latently infected cells at lineage age *a* in a clone founded by one type-*j* cell. In our notation, matrix element and rate indices have opposite order: the rate *ω*_*ij*_ of transitions from type *i* into type *j* appears in row *j* and column *i* of ***ω***, *i*.*e*., [***ω***]_*ji*_ = *ω*_*ij*_.

Since *β*_3_ ≈ 0, *Q*_3_ = 0, and no clones are founded directly in the latent pool. Additionally, productively infected cells do not transition into long-lived or latently infected cells (*ω*_12_ = *ω*_13_ = 0), the off-diagonal terms in the first column vanish, [***ω***]_21_ = [***ω***]_31_ = 0, so [*e*^***ω****a*^]_31_ = 0. Clones founded by *N*_1_ cells never contain latently infected cells. Finally, only clones founded by long-lived infected cells (*N*_2_) can contribute to latently infected cells. Because the off-diagonal elements in the first column of ***ω*** vanish, the *N*_2_ and *N*_3_ populations of a clone evolve according to the lower-right 2 × 2 block of ***ω***, whose eigenvalues are −*s*_±_ (Eq. (5)). Evaluating the (3,2) element of its matrix exponential gives

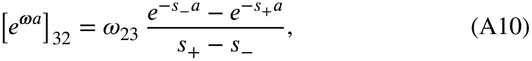

which vanishes at *a* = 0 (the founder is not yet latent), rises as the *N*_2_ founder converts to the latent state at rate *ω*_23_, and then decays slowly at rate *s*_−_. Equation (A9) thus reduces to

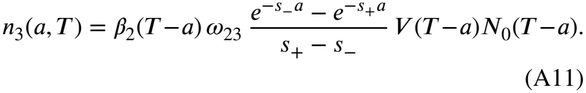

The density *ρ*_3_ as a function of the integration time *τ* = *T* −*a* becomes

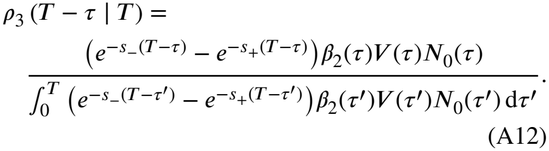

We now develop the expected lineage-age density 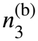 of burst-derived latently infected cells that enters 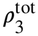 [Eq. (31)].

According to Eq. (21), activations of type-*i* infected cells occur at rate 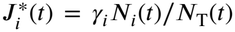. Because activation is independent of the integration site, a type-*i* cell activated at time *t*_b_ has integration time in (*τ, τ* + d*τ*) with probability *n*_*i*_(*t*_b_ − *τ, t*_b_) d*τ*/*N*_*i*_(*t*_b_), where *n*_*i*_ is the *i*th component of ***n***(*a, t*) = *e*^***ω****a*^***Q***(*t*−*a*). Since proliferation copies the provirus, all cells of the expanded clone share this integration (founding) time. From Eqs. (27) and (29), we see that a single type-*i* cell activated at *t*^(b)^ gives, at time *T*, an expected number of latently infected cells

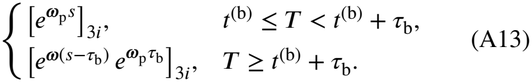

Multiplying this expected population by the activation rate, the density of the integration times *n*_*i*_(*t*^(b)^ − *τ*_*j*_, *t*^(b)^)/*N*_*i*_(*t*^(b)^) for clones that have activated in time (*t*^(b)^, *t*^(b)^+ d*t*^(b)^), and the expected expansion of latently infected cells, and then integrating over all activation times *t*^(b)^ between *t*^(b)^ + *τ*_b_ and *T*, we find

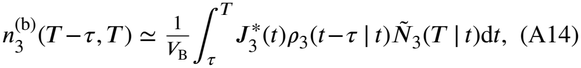

where Ñ (*t*| *t*^(b)^) is the solution of Eqs. (25) and (28) for a clone founded by a single activated latently infected cell, Ñ (*t*^(b)^ | *t*^(b)^) = (0, 0, 1). Its third component,

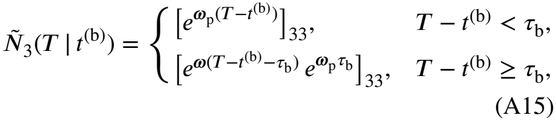

is the expected number of latently infected cells at time *T* in such a clone. For our parameters, where ***ω***_p_ differs from ***ω*** only by the latent-cell proliferation rate, 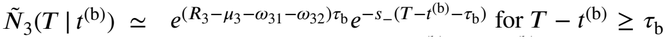 for *T* − *t*^(b)^ ≥ *τ*_b_. For activations long after *T*_s_, *ρ*_3_(*t*^(b)^ − *τ* ∣ *t*^(b)^) takes the frozen form of Eq. (20), insensitive to *t*^(b)^. By taking this term out of the integral in Eq. (A14), 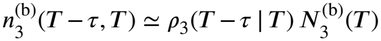 leading to a similar “frozen” lineage-age density 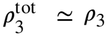. Deviations arise only from bursts that occur before the profile has frozen, i.e., before or shortly after ART initiation.

## Declaration of generative AI and AI-assisted technologies in the manuscript preparation process

During the preparation of this work, LB and TC used Claude and ChatGPT to aid in finding typos, grammar correction, and identifying unclear/ambiguous exposition. The authors reviewed AI-generated suggestions and independently incorporated those deemed appropriate. The authors, who take full responsibility for the content of the published article.

